# Fusion genes are common, ctDNA-detectable drivers of resistance, and n-of-1 amplification-related CRISPR dependencies in breast cancer

**DOI:** 10.64898/2026.12.17.772930

**Authors:** Nolan Priedigkeit, Alinés Lebrón-Torres, Katheryn Santos, Caroline M. Weipert, Jeremy Koob, Stefania Morganti, Kalie Smith, Ashka Patel, Craig Snow, Melissa E. Hughes, Sanjana Ravikumar, Georgia Suggs, Jad Bsat, Eric P. Winer, Harold J. Burstein, Heather A. Parsons, Sara M. Tolaney, Rinath M. Jeselsohn, Steffi Oesterreich, Adrian V. Lee, Daniel L. Abravanel, Todd R. Golub, Nancy U. Lin

**Affiliations:** Medical Oncology, Dana-Farber Cancer Institute, Boston, MA; The Broad Institute of MIT & Harvard, Cambridge, MA; Harvard Medical School, Boston, MA; Guardant Health Inc, Palo Alto, CA; Yale Cancer Center, New Haven, CT; University of Pittsburgh, Pittsburgh, PA

**Keywords:** Gene fusions, Metastatic breast cancer, Circulating tumor DNA, ESR1 fusions, Genetic dependencies, Endocrine therapy resistance, RNA sequencing, Liquid biopsy, CRISPR screens, Structural variants, Precision oncology, Hormone receptor-positive breast cancer

## Abstract

Breast cancer is typically viewed as a disease driven by point mutations and copy-number alterations, with gene fusions considered rare. To more comprehensively investigate fusions in metastatic breast cancer (MBC), we integrated whole-transcriptome RNA sequencing of 466 frozen metastatic biopsies, fusion-sensitive circulating tumor DNA profiling of 973 samples from 454 patients with hormone receptor-positive/HER2-negative MBC, and genome-scale CRISPR screens to infer functional relevance. High-confidence, cancer-specific fusion RNAs were common, detected in 89% of patients (65% with an in-frame coding fusion). Most fusion pairs were private but converged on recurrent partner genes and functional architectures, including loss-of-function rearrangements involving tumor suppressors, truncal fusions shared across metastatic sites that may represent unusually stable therapeutic targets, and potentially targetable fusions. *ESR1* rearrangements, most predicted to truncate the ligand-binding domain, were the most recurrent plasma-detected rearrangement (9.9% cumulatively)—likely missed because of historically insensitive assays and their late emergence. Partners of outlier-expressed, “n-of-1” fusions were enriched for gene-level CRISPR dependencies in breast cancer cell lines (1.8-fold over expression- and copy-number-matched genes), but these dependencies concentrated at amplified loci, whereas guides that cut kinase fusions of genes rearranged in patients were dependencies in other lineages. These findings indicate that fusion RNAs and related rearrangements are common, biologically structured features of breast cancer—supporting systematic fusion-aware profiling and further mechanistic studies to uncover private therapeutic targets and resistance mechanisms.

## INTRODUCTION

Large-scale genomic studies such as The Cancer Genome Atlas (TCGA) and Pan-Cancer Analysis of Whole Genomes (PCAWG) have established that breast cancer is dominated by genomic structural variation rather than single nucleotide mutations^1,2^. These rearrangements generate gene fusions—a rich source of cancer-specific nucleotide and protein targets^3,4^. The discovery of fusion genes has become an increasingly powerful approach for therapeutic development across solid tumors—providing key insights into oncogenesis and also mechanisms of therapy resistance^5–8^. This has led to transformative targeted therapies, including those against *ALK*, *ROS1*, and *RET* fusions in lung cancer, as well as tumor-agnostic indications for *NTRK* fusions^9–12^.

Despite these advances, the biology and clinical relevance of fusion RNAs in breast cancer remain poorly defined, and breast cancer is generally viewed as a disease of point mutations and copy-number alterations in which fusions are uncommon^1,13^. Prior studies have focused largely on primary, treatment-naïve tumors, generating comprehensive catalogs of fusion events but offering limited insight into the metastatic setting—where prior therapy, resistance, and clonal selection may substantially reshape this landscape^13,14^. This gap is particularly important given known evidence that structural variation contributes to therapy resistance in metastatic breast cancer (MBC)^15,16^—with intermittent reports of *ESR1* rearrangements conferring hormone independence and resistance to estrogen receptor-targeting agents^17,18^. A recent analysis of paired primary and metastatic tumors found more fusions in metastases^19^, but the clonal dynamics and functional significance of fusion RNAs in MBC have not been comprehensively evaluated.

Another unresolved question is whether fusions in MBC arise predominantly as late, adaptive resistance mechanisms or whether some originate early in tumor evolution and persist through metastatic dissemination. Recent work suggests that founder structural variants may be present across most metastatic cells, raising the possibility that certain fusions could be stable, widely expressed, cancer-specific targets in an otherwise extremely heterogeneous disease^20–22^. Resolving these dynamics—and testing whether fusions may create functional dependencies— has important implications for therapeutic development, particularly for emerging strategies such as nucleic acid-based therapies and neoantigen-directed approaches.

We hypothesized that the apparent rarity of fusions in breast cancer reflects insufficient detection and a prevailing emphasis on recurrent events. To test this, we integrated whole-transcriptome RNA sequencing (RNA-seq) from frozen metastatic biopsies, a fusion-sensitive circulating tumor DNA (ctDNA) assay (Fig. 1), and functional genomic data from genome-scale CRISPR screens. We demonstrate that fusion RNAs are not rare but instead represent a prevalent and biologically classifiable feature of metastatic disease.

**Fig. 1.**
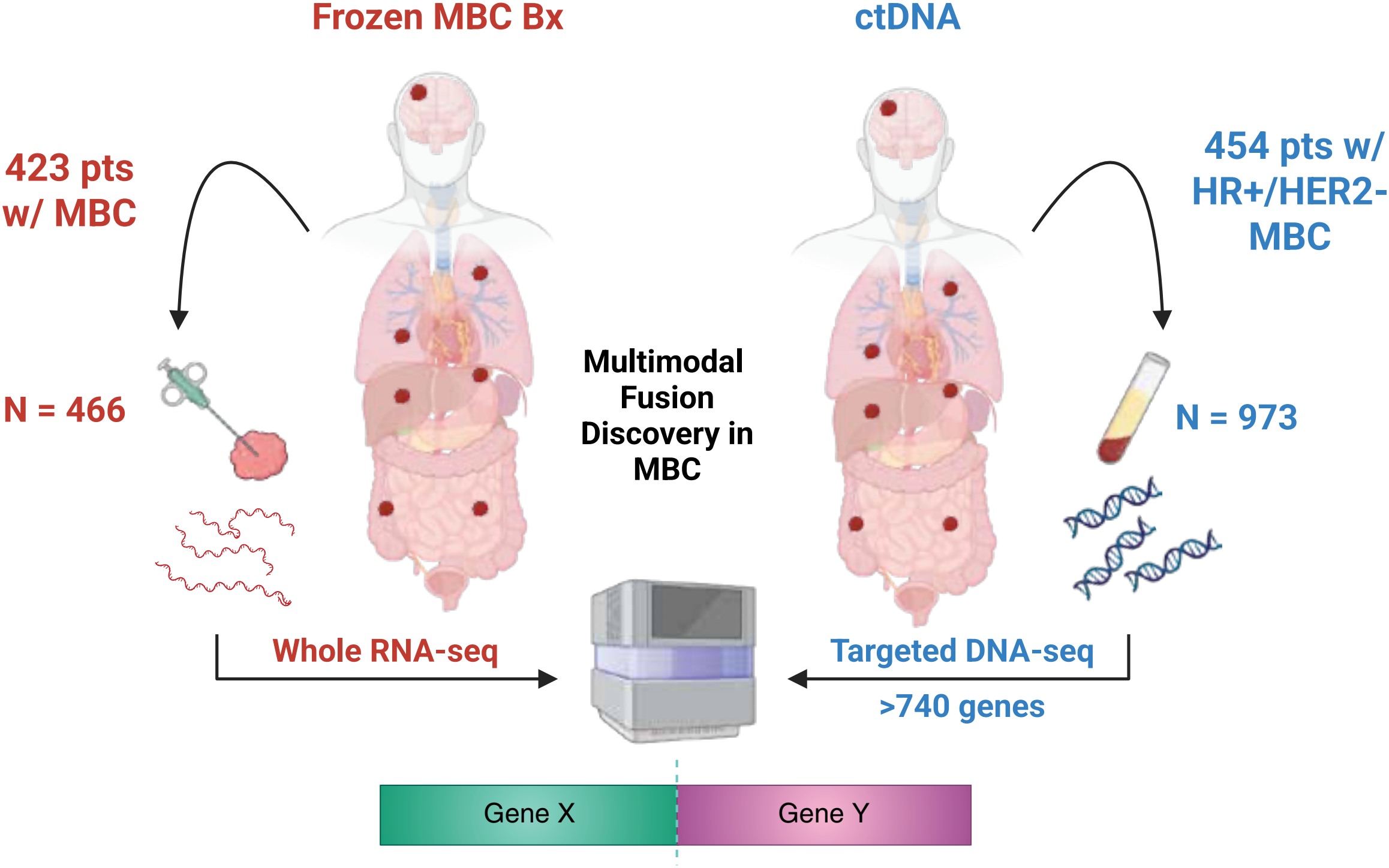
Study design and cohorts for multimodal fusion discovery in metastatic breast cancer (MBC). Whole-transcriptome RNA sequencing (RNA-seq) was performed on frozen metastatic tumor biopsies from 423 patients with MBC (N = 466 biopsies). Targeted DNA sequencing of circulating tumor DNA (ctDNA) was performed on plasma from 454 patients with HR+/HER2− MBC (N = 973 plasma samples). The ctDNA cohort included serial sampling.

## RESULTS

### Landscape and prevalence of high-confidence cancer-specific fusion RNAs in MBC

Across 423 patients with MBC (252 from Dana-Farber Cancer Institute [DFCI] and 171 from the previously published Michigan Clinical Sequencing Exploratory Research cohort [MichiganCSER]) profiled by whole-transcriptome RNA-seq (466 samples; Supplementary Fig. S1)—high-confidence cancer-specific (HCCS; Supplementary Fig. S2) fusion RNAs were commonly detected and exhibited marked inter-patient heterogeneity (Supplementary Tables S1 and S2A). Patient-level estimates are given for the 415 patients with a non-normal-like PAM50 subtype (Supplementary Fig. S1). We define a fusion RNA as any chimeric transcript joining two different genes, irrespective of reading frame or coding potential. The number of unique HCCS fusion RNAs per patient ranged from 0 to 64 across the cohort, with clear differences by intrinsic PAM50 subtype (median 10.5 fusions per patient in basal-like, 9 in HER2-enriched, 6 in luminal B and 3 in luminal A tumors; Fig. 2A). Fusion RNA burden differed significantly across subtypes (Kruskal–Wallis p = 4.5 × 10⁻¹²; Supplementary Table S3A)—a pattern robust to sequencing depth, low-depth libraries, and read-through-like events and present within each cohort, although burden was higher in MichiganCSER than in DFCI (median 12 vs. 4 fusions per patient; Supplementary Table S3B, S3C).

**Fig. 2.**
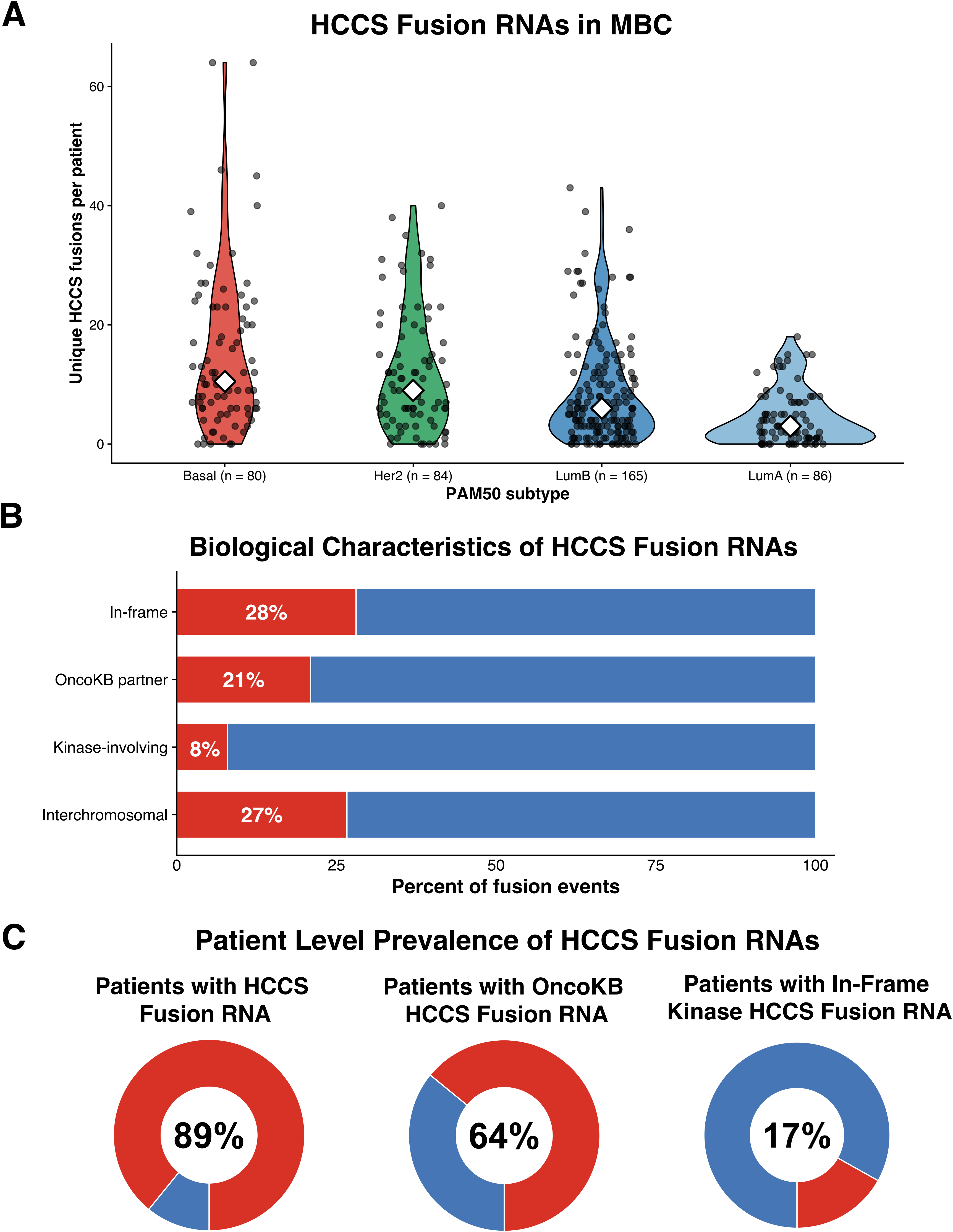
Landscape and high prevalence of high-confidence cancer-specific (HCCS) fusion RNAs in metastatic breast cancer. **(A)** Violin plots showing the distribution of fusion burden (number of unique HCCS fusions per patient) stratified by intrinsic PAM50 subtype. White diamonds indicate the median. **(B)** Bars represent the percentage of total fusion events that preserve the reading frame (In-frame), involve a known cancer gene (OncoKB), involve a kinase gene, or result from interchromosomal translocation. **(C)** Donut charts display the percentage of the 415 patients of the analysis set harboring ≥1 HCCS fusion, ≥1 fusion involving a known cancer gene, or ≥1 in-frame kinase fusion.

At the fusion-event level, many HCCS fusion RNAs exhibited features consistent with biological relevance rather than transcriptional noise (Fig. 2B). Of all detected HCCS fusion events (n = 3,965 unique patient-level events), 28% were predicted to be in-frame, 21% involved at least one OncoKB-annotated cancer gene, and 8% involved a kinase gene. Because many fusions join untranslated or non-coding sequence, reading frame was most informative for the 1,678 events joining coding exons at reference splice sites. Of these, 50% were in-frame (46% when recomputed from exon phase), well above the 36% expected from random joining of exon phases (binomial p = 7.9 × 10⁻³¹; Supplementary Table S3D), although nonsense-mediated decay of out-of-frame transcripts may contribute to this excess. In addition, 27% of fusion events were interchromosomal (Supplementary Fig. S3A; Supplementary Table S3E), consistent with underlying genomic structural variation rather than read-through transcription or local splicing artifacts. The remaining 73% were intrachromosomal but mostly joined distant loci rather than neighboring genes—the two breakpoints lay a median of 935 kb apart. Only 10% of all events had the geometry of read-through (same strand, 5′ gene upstream, within 1 Mb) as many read-throughs were excluded by our normal tissue filters.

At the patient level, HCCS fusion RNAs were highly prevalent across the cohort (Fig. 2C). Overall, 89% (370/415) of patients harbored at least one HCCS fusion RNA (Supplementary Table S3B, S3C). Under a narrower definition—an in-frame junction between coding exons of two genes—65% (271/415) of patients carried at least one fusion (Supplementary Table S3D). In addition, 64% (266/415) of patients had at least one fusion involving an OncoKB-annotated cancer gene, and 17% (70/415) harbored at least one in-frame kinase-involving HCCS fusion RNA.

### Recurrent fusion RNA partners and subtype-associated fusion patterns in MBC

To define recurrent fusion RNA partners and evaluate their subtype distribution in MBC, we summarized HCCS fusion RNAs at the gene-partner level across intrinsic PAM50 subtypes (Fig. 3A; Supplementary Table S2B). Although most exact fusion pairs were private events, multiple genes recurred as fusion partners across independent cases. *MSI2* (Musashi-2) was the most recurrent OncoKB cancer-gene fusion partner (15 cases; Fig. 3A), followed by *ESR1* (14 cases, 13 of them luminal B). The 15 *MSI2*-fusion-positive cases carried 20 distinct *MSI2* fusion RNAs—each with a different partner, 17 within 17q, and with *MSI2* breakpoints converging on exons 5–7. Most co-occurred with fusions of adjacent 17q22–q23 amplicon genes such as *RPS6KB1*, *TANC2*, *BCAS3* and *VMP1* (9 of 15 MSI2-fusion cases vs. 34 of the other 355 fusion-positive cases; odds ratio [OR] = 14; p = 5.1 × 10⁻□), indicating that the majority of *MSI2* fusions arise from rearrangement at the 17q22–q23 amplicon boundary^23^. Notably, whereas 16 of 17 fusions with *MSI2* as the 5′ partner were predicted to be out-of-frame, all three with *MSI2* as the 3′ partner (*USP32::MSI2*, *PLXDC1::MSI2* and *UTRN::MSI2*) were in-frame (Supplementary Table S2C). More broadly, 12% of fusion events and 43% of patients involved five recurrent breast cancer amplicons (8p11–p12, 11q13, 17q12, 17q22–q23 and 20q13) that harbor fewer than 2% of protein-coding genes (Supplementary Fig. S3B; Supplementary Table S3F), identifying amplification-driven rearrangement as a major source of recurrent fusion partners (13 of the 48 recurrent OncoKB partners in Fig. 3A lie within these amplicons).

**Fig. 3.**
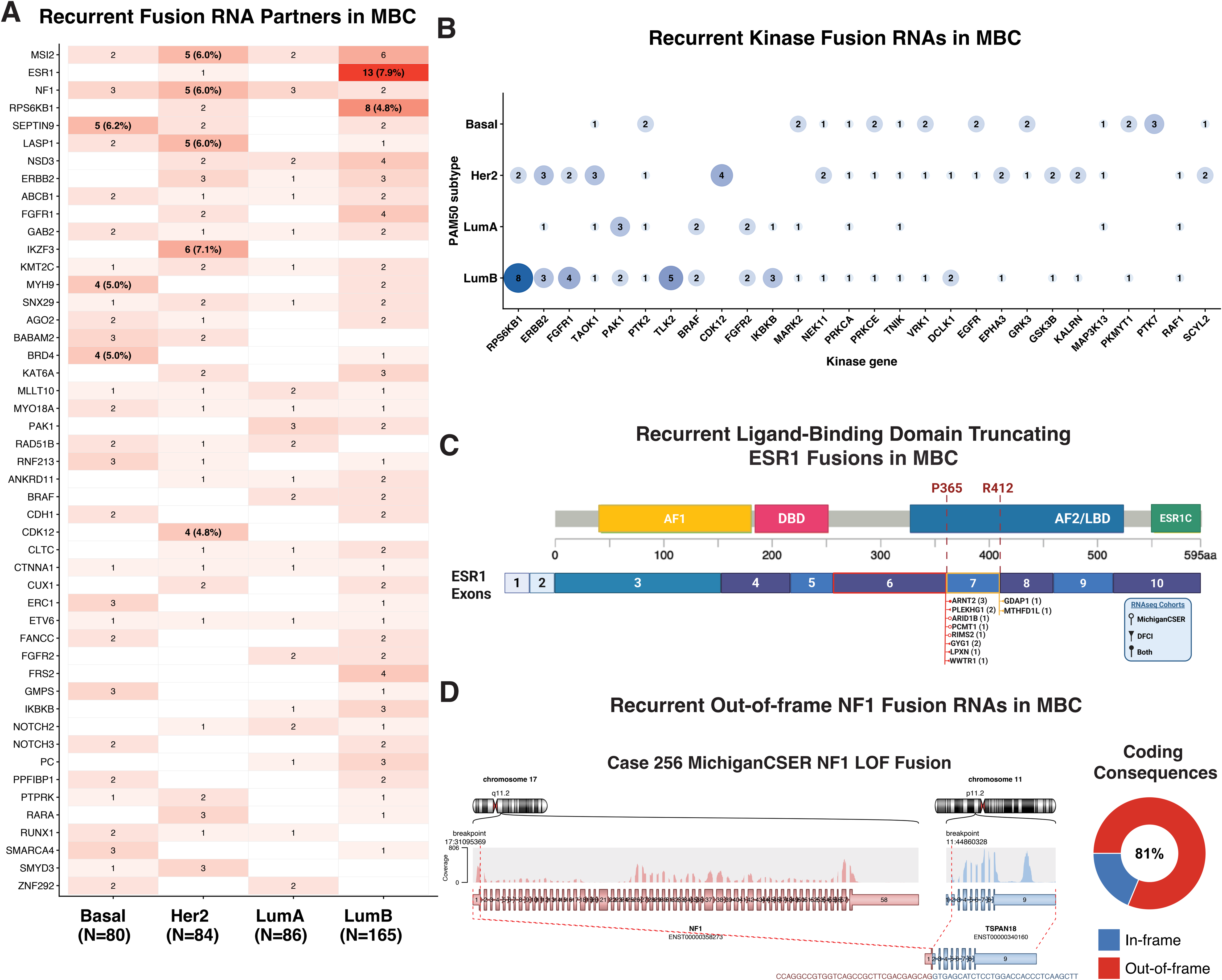
Recurrent fusion RNA partners and subtype-associated fusion patterns in metastatic breast cancer. **(A)** Heatmap summarizing recurrent high-confidence cancer-specific (HCCS) fusion RNA partners among OncoKB genes across intrinsic PAM50 subtypes (Basal, HER2-enriched, Luminal A, Luminal B); numbers denote the number of unique patients harboring ≥1 fusion involving the indicated gene within each subtype (genes recurrent in ≥4 patients shown). Those with a recurrence rate of ≥4% within a particular subtype are bolded. **(B)** Recurrent kinase-involving fusion partners stratified by PAM50 subtype, with bubble size and color proportional to the number of unique patients per kinase gene (kinase genes fused in ≥3 patients). **(C)** Recurrent *ESR1* fusions showing breakpoint clustering within the ligand-binding domain (LBD) (RNA-seq, 14 patients; highest-expressed 5′ *ESR1* fusion per patient). P365 and R412, the ESR1 amino acid residues at the two junctions; numbers in parentheses, patients with that 3′ partner. **(D)** Recurrent *NF1* out-of-frame fusions, including an interchromosomal example (*NF1::TSPAN18*, case 256; Arriba visualization) that retains only *NF1* exon 1 and a summary of predicted coding consequence among *NF1* fusions with assessable reading frame (16 fusion events across 13 patients).

Kinase-involving fusion genes represent a clinically important class because several involve established therapeutic targets in other solid malignancies. We therefore surveyed recurrent kinase fusions by PAM50 subtype (Fig. 3B) and observed repeated involvement of FGFR family members (*FGFR1/FGFR2*) and *BRAF*, alongside additional recurrent kinase genes including *TLK2*, *IKBKB*, and *RPS6KB1*. Notably, all four 5′ *FGFR2* fusions showed breakpoint convergence at *FGFR2* p.E767, truncating the C-terminal tail while retaining the kinase domain, a configuration shown to be oncogenic and FGFR inhibitor-sensitive^24^ (Supplementary Table S2A).

We then examined recurrent *ESR1* fusion events in greater detail (Fig. 3C). In addition to strong luminal B enrichment, *ESR1* fusions displayed marked partner diversity rather than a single dominant recurrent fusion pair. Breakpoint mapping revealed clustering within the *ESR1* ligand-binding domain (LBD), most often after exon 6, indicating recurrent truncation of the C-terminal LBD across independent *ESR1* fusion events—which has been shown to eliminate drug-binding regions and confer constitutive activation in the absence of estrogen^17,18,25^. Among observed 3′ partners in our unbiased RNA-seq data (highest-expressed fusion per patient), *ARNT2* was most frequent (3 patients), with *PLEKHG1* and *GYG1* each recurrent in 2 (Supplementary Table S2D).

Finally, recurrent fusion partners included tumor suppressors, with *NF1* the most recurrent (Fig. 3A, 3D; Supplementary Fig. S4A; Supplementary Table S2E). Among *NF1* fusions for which reading frame could be assessed (16 fusions across 13 cases), 81% (13/16) were predicted to be out-of-frame, supporting loss-of-function as the dominant coding consequence (Fig. 3D). In plasma ctDNA, 17% of patients (77/454) carried a tumor suppressor rearrangement, led by *PTEN*, *TSC2*, *BRCA2* and *BRIP1*, nearly all as large genomic rearrangements consistent with loss of function (Supplementary Fig. S4B).

### Outlier-expressed fusion RNAs are frequent in MBC, enriched for in-frame and cancer gene-involving events, and can persist across metastatic sites

While we identified fusion gene partners that are recurrent, analysis at the fusion-pair level revealed limited shared fusions (Fig. 4A; Supplementary Table S2F). The landscape was instead dominated by private events— among 3,730 distinct fusion pairs, 3,642 (97.6%) were observed in only a single case. To investigate rare, “n-of-1” fusions independent of recurrence, we ranked fusion events by expression, defining outlier-expressed fusion RNAs using a cohort-derived threshold (Fig. 4B). Overall, 45% of patients (186/415) harbored at least one outlier-expressed fusion RNA.

**Fig. 4.**
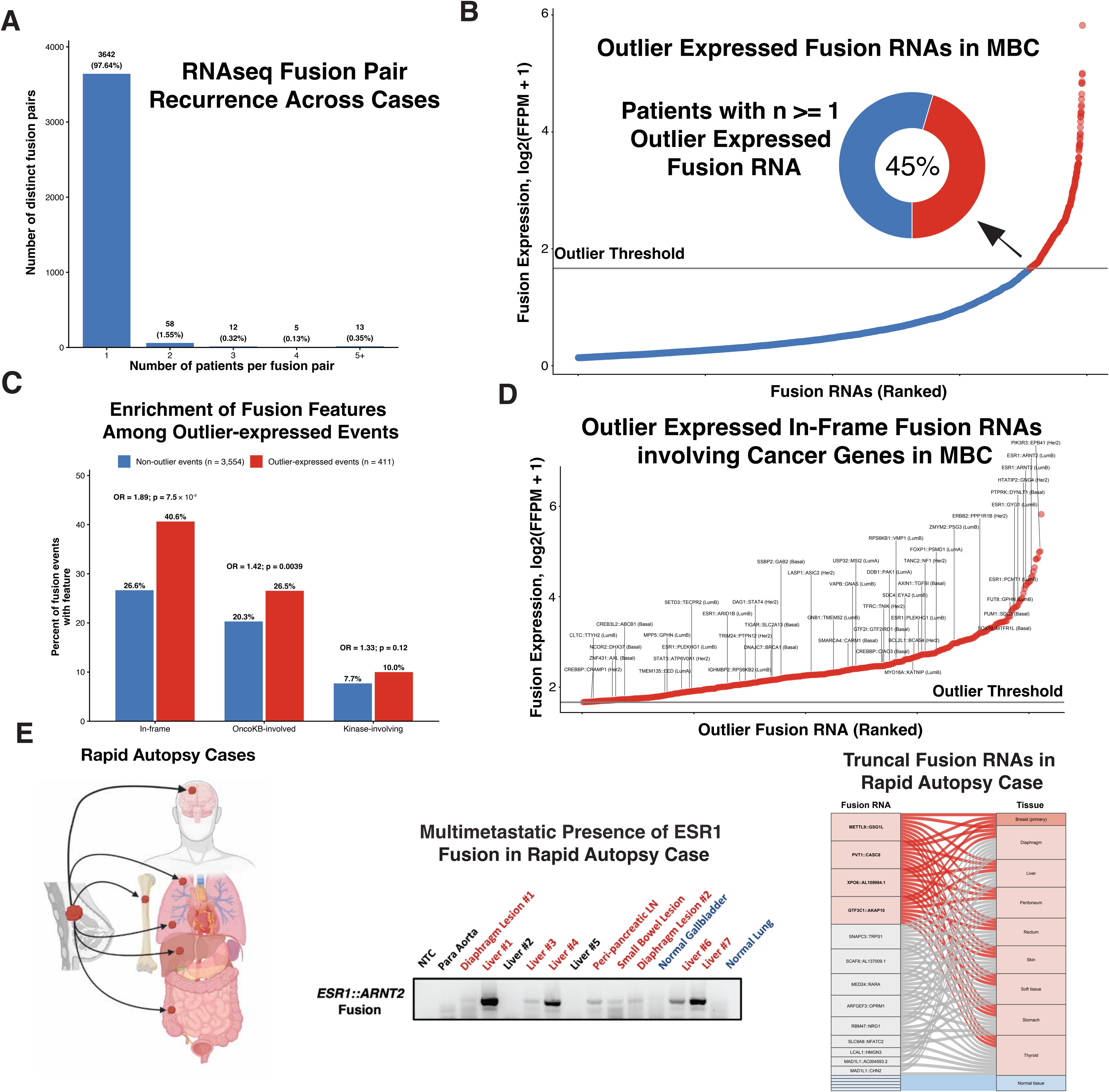
Outlier-expressed fusion RNAs are frequent in metastatic breast cancer, enriched for in-frame and cancer gene-involving events, and can persist across metastatic sites. **(A)** Distribution of distinct fusion-pair recurrence across the cohort. **(B)** Fusion RNAs ranked by expression [log₂(FFPM + 1)] with the horizontal line indicating the cohort-derived outlier threshold. Red points mark outlier-expressed fusions; inset donut depicts the proportion of patients harboring ≥1 outlier-expressed fusion RNA. **(C)** Enrichment of fusion characteristics among outlier versus non-outlier events. Odds ratios (OR) and p-values are from Fisher’s exact tests (411 outlier-expressed and 3,554 non-outlier patient-level events). **(D)** Ranked expression of all outlier-expressed fusion RNAs, with the 46 events that are in-frame and involve an OncoKB gene labeled (PAM50 subtype in parentheses). **(E)** Rapid autopsy analyses: left, an *ESR1* fusion with RT-PCR validation across distinct metastatic deposits (University of Pittsburgh Hope for OTHERS rapid autopsy program; lane labels: red, fusion detected; black, fusion not detected; blue, normal tissue; NTC, no-template control); right, truncal fusions (AURORA) expressed in the primary tumor and in all sampled metastatic sites but not in the patient’s matched normal tissue (red, the four fusion RNAs detected in the primary tumor and every metastasis).

We next asked whether expression outlier status enriches for fusion properties consistent with functional selection (Fig. 4C). Outlier-expressed events were significantly enriched for predicted in-frame fusions compared with non-outlier events (40.6% vs. 26.6%; OR = 1.89; p = 7.5 × 10⁻□), and were also enriched for OncoKB gene-involving fusions (26.5% vs. 20.3%; OR = 1.42; p = 0.0039). Kinase-involving fusions showed a more modest, non-significant trend (10.0% vs. 7.7%; OR = 1.33; p = 0.12; Fisher’s exact tests). The in-frame and OncoKB enrichments were robust to the outlier definition and unchanged among events outside the five amplicons (OR = 1.9 and 1.5; Supplementary Table S3F, S3G).

Focusing on the outlier subset improved interpretability and enabled annotation of candidate high-priority events (Fig. 4D). In addition to recurrent *ESR1* outlier fusions (71% of *ESR1*-fusion-positive RNA-seq cases harbored at least one outlier-expressed *ESR1* fusion), other highly expressed in-frame fusions included events implicating canonical breast cancer signaling and resistance pathways—such as *ERBB2::PPP1R1B*, *DDB1::PAK1*, *RPS6KB1::VMP1*, and *PIK3R3::EPB41*.

Finally, to assess whether fusion RNAs can represent stable, clinically relevant lesions within individuals and are not just restricted to a single biopsied lesion, we analyzed fusion RNAs across two rapid autopsy cases with multi-site sampling (Fig. 4E). In one case, from the University of Pittsburgh Hope for OTHERS rapid autopsy program^26^, an *ESR1::ARNT2* fusion was detectable via RT-PCR across multiple metastatic sites, consistent with dissemination after emergence. In a second case, four fusion RNAs were detected in the primary tumor and all eight metastatic sites profiled—two of which (*METTL9::GSG1L* and *PVT1::CASC8*) met the HCCS support thresholds at every site—consistent with an early truncal origin in this patient with persistence throughout metastatic progression and therapy selection. Notably, none of the four fusions was detected in the patient’s matched normal tissue (Supplementary Table S2G). Three of the four fusions involve chromosome 16 genes (four breakpoints within 6.5 Mb), which may reflect a single early complex rearrangement. Across 34 patients with two or more frozen biopsies, 37% of HCCS fusions (248/674) were also called in another biopsy of the same patient, and 18 of 34 patients shared at least one fusion across all of their biopsies (Supplementary Table S3H).

### Partner genes of outlier-expressed fusions are enriched for n-of-1 CRISPR dependencies at amplified loci in breast cancer cell lines

To infer whether the partner genes of outlier-expressed fusions are functionally relevant, we leveraged genome-scale CRISPR loss-of-function screens across cancer cell lines from the Dependency Map (DepMap Public 26Q1) resource^27,28^. We applied the same fusion fragments per million (FFPM)-based outlier expression approach used to define clinically prioritized fusion events in our patient cohort and tested partner genes of outlier fusions. The outlier threshold captured nearly all known pathognomonic fusions across all lineages (93% of events vs. 13% of other fusions), and at least one partner was a selective CRISPR dependency in 37 of 41 fusion-positive lines (Supplementary Fig. S5; Supplementary Table S4A). *FGFR2* was likewise a dependency in 7 of 8 lines with an outlier-expressed *FGFR2* fusion (versus 14 of 1,200 CRISPR-screened lines without; Supplementary Table S4B; copy number is available for two of the eight lines, both amplified). Across 51 breast cancer cell lines with matched fusion RNA and CRISPR dependency data, we identified n-of-1 fusion partner dependencies in 67 of 754 tested partner–cell line pairs (28 of 51 lines, 55%; 60 genes; Supplementary Table S4C).

DepMap breast dependency genes overlapped with outlier-expressed fusion partners from our patient cohort (Fig. 5A): 18 of 60 dependency genes (30%) were outlier fusion partners in at least one patient tumor, compared with 10% of tested fusion partners that were not dependencies (OR = 3.7, p = 7.1 × 10□□); the 18 included *ESR1*, *USP32*, *TLK2*, *PTK2*, *ERBB2*, *RPS6KB1*, *FRS2*, *PPP1R1B*, and *MED1*. Part of this overlap reflects shared amplicons: 9 of the 21 dependency genes with a possible copy-number effect were outlier fusion partners in patients (43%; OR = 6.5, p = 1.9 × 10□□), 11 of the 18 overlapping genes lie on 17q11–q23, and the overlap weakened when chromosome 17 genes were excluded (OR = 2.1, p = 0.09), although it persisted among dependency genes that passed the copy-number test (8 of 31; OR = 3.0, p = 0.014; Supplementary Table S4D, S4E)—i.e. a dependency that is not amplified or deeper than copy-number-matched genes.

**Fig. 5.**
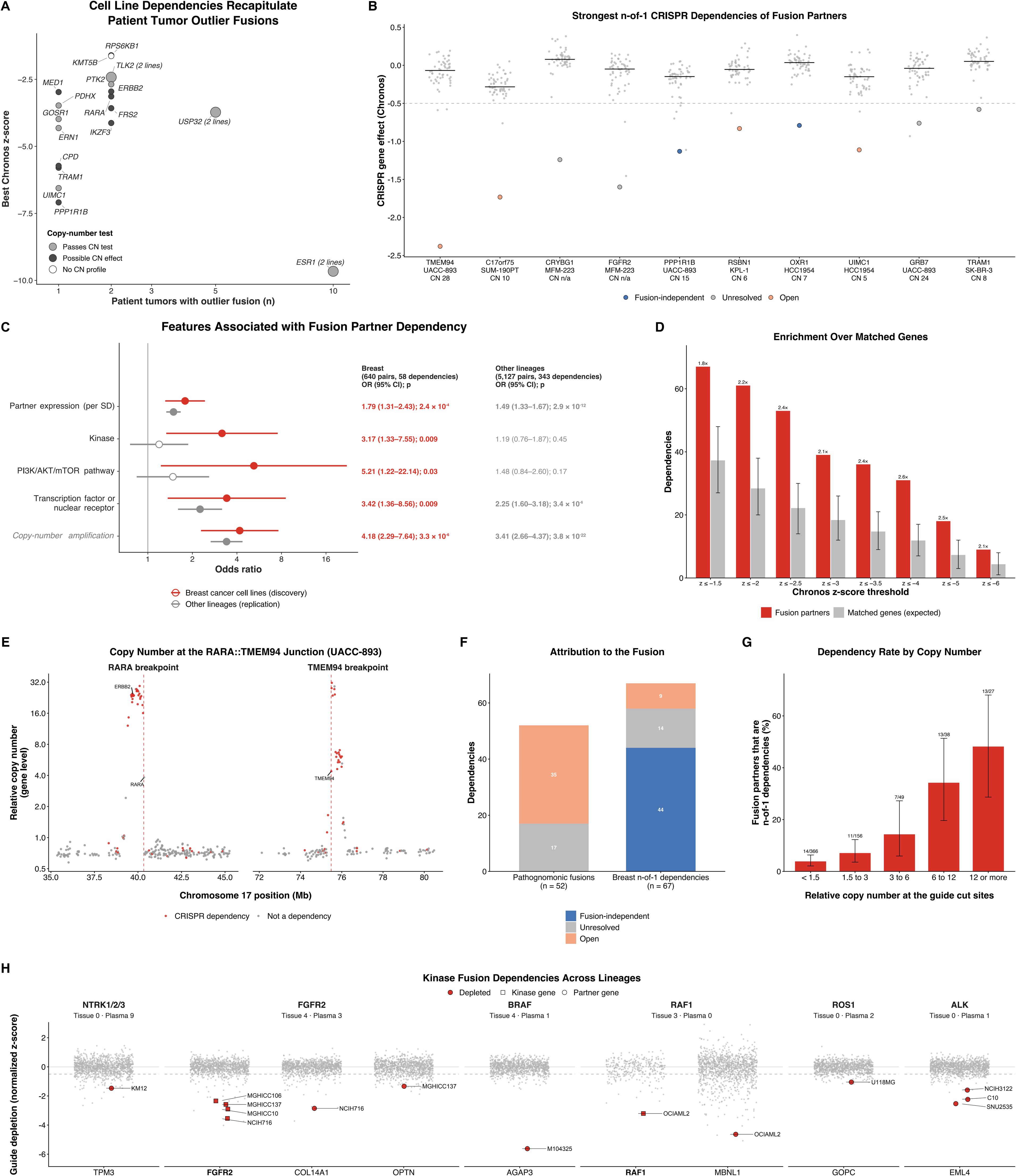
Fusion partner dependencies in breast cancer cell lines concentrate at amplified loci, whereas guides that cut kinase fusions of genes rearranged in patients are dependencies. **(A)** Overlap between breast cell line dependencies and outlier-expressed fusion partners in patient tumor biopsies (373 patients with at least one HCCS fusion, including 3 with a normal-like PAM50 call). Each point is one of the 18 dependency genes (of 60) that are outlier fusion partners in patients; size, number of dependent lines; fill, gene-level copy-number (CN) test, passed when in ≥1 dependent line the gene is not amplified or is deeper than CN-matched genes. **(B)** The ten strongest n-of-1 CRISPR dependencies of fusion partners that are not lineage dependencies (lowest Chronos z-scores, in this order). Colored point, Chronos gene effect in the fusion-positive line (color, attribution result); gray points, the other breast cancer lines; bar, their median; CN, relative copy number at the guide cut sites. **(C)** Features associated with a fusion partner becoming a dependency: odds ratios with 95% CIs from logistic regression among pairs with a copy-number profile in breast cancer cell lines (red) and in cell lines of 28 other lineages (gray; adjusted for lineage). Filled points and bold values, p < 0.05; gray italics, the copy-number covariate. **(D)** Bars show the dependencies observed among tested breast fusion partners (red) and the mean expected among expression- and copy-number-matched genes (gray; 1,000 draws; error bars, 95% of draws) at progressively stricter Chronos z-score thresholds; labels, fold enrichment. **(E)** Gene-level relative copy number within 5 Mb of the two ends of the *RARA::TMEM94* junction in UACC-893 (dashed lines); red, CRISPR dependency (Chronos < −0.5). **(F)** Attribution result for the 67 breast dependencies and for the 52 dependencies on partners of pathognomonic fusions. Fusion-independent, a test shows that the depletion does not depend on the fusion; unresolved, the tests cannot separate the fusion from cutting or lack data; open, no test excludes the fusion. **(G)** Share of tested breast fusion partner–cell line pairs that are n-of-1 dependencies, by relative copy number at the guide cut sites (n/N above bars; error bars, 95% CI). **(H)** Guide depletion in cell lines of other lineages with an expressed, in-frame, kinase-retaining fusion (colored; gray, all other lines), for kinase genes rearranged in MBC (*NTRK1–3* as one family). Each value is the mean depletion of guides that cut the part of the gene retained in the fusion, relative to other screens (normalized z-score; dashed line, −0.5). Square, kinase gene; circle, its fusion partner, shown alone where no guide of the kinase cuts the retained part (*NTRK1*, *BRAF*, *ROS1*, *ALK*). Red, depleted. Tissue and Plasma, MBC patients with a fusion involving the gene in tumor RNA-seq (n = 415) or plasma ctDNA (n = 454).

Thirteen of the 67 breast dependencies, including known drivers *ESR1*, *FOXA1* and *ERBB2*, were dependencies in more than half of the lines of the same receptor subtype, i.e. lineage rather than fusion-associated dependencies, although perhaps influenced or selected for by fusion or amplification. Of the ten strongest dependencies that were not lineage dependencies, all eight with a copy-number profile lay at amplified cut sites (Fig. 5B).

Among all 754 outlier fusion partner–cell line pairs tested in breast cancer lines, the dependency rate rose with partner mRNA expression, from 2% for weakly expressed partners to 23% for the most highly expressed (Supplementary Fig. S6A; Supplementary Table S4F). Kinases (adjusted OR = 3.2), PI3K/AKT/mTOR pathway members (OR = 5.2), and transcription factors or nuclear receptors (OR = 3.4) were each enriched among dependencies after adjustment for expression and copy-number amplification, although with wide confidence intervals (Fig. 5C). In 943 cell lines of 28 other lineages, partner expression (adjusted OR = 1.5 per SD), copy-number amplification (OR = 3.4) and transcription factor or nuclear receptor class (OR = 2.3) replicated, whereas kinase (OR = 1.2, 95% CI 0.8–1.9) and PI3K/AKT/mTOR membership (OR = 1.5, 0.8–2.6) did not (Fig. 5C). Per fusion, 12% of outlier fusions in breast lines (62/516) had at least one dependent partner, compared with 7% expected from matched genes, rising to 38% (16/42; 14% expected) when a partner was both highly expressed and a kinase, PI3K/AKT/mTOR pathway member, or transcription factor or nuclear receptor (Supplementary Table S4G).

Because highly expressed or amplified genes are more often dependencies irrespective of fusion status, we compared every tested partner with random sets of non-fusion genes from the same cell line matched for expression and copy number (1,000 draws). Fusion partners were 1.8-fold more likely than matched genes to be dependencies (67 observed vs. 37 expected; permutation p < 0.001), and the enrichment increased to 2.6-fold at z ≤ −4 (Fig. 5D; Supplementary Table S4D); it remained when lineage dependencies (1.7-fold) or possible copy-number effects (2.1-fold) were excluded (Supplementary Fig. S7).

Copy-number amplification was the principal confounder of these dependencies^29^: 25 of the 67 breast dependencies mapped to chromosome 17 (37% vs. 10% of tested partners that were not dependencies; OR = 5.3, p = 3.6 × 10⁻□) (Supplementary Fig. S8A). In UACC-893, for example, the *RARA::TMEM94* junction joins the *ERBB2* amplicon to a second amplified segment 35 Mb away, and nearly every gene within both segments scored as a dependency (Fig. 5E).

We therefore asked, for each dependency, whether gene-level CRISPR data could attribute it to the fusion, using the breakpoints, orientation and reading frame of every outlier-expressed fusion of the gene in that line and the positions of the guides that screened it (Methods). Of the 67 dependencies, 44 were fusion-independent, that is, a test showed that the dependency does not depend on the fusion (Fig. 5F; Supplementary Fig. S9A; Supplementary Table S4H, S4I): 13 were lineage dependencies; in 19 the guides could not have acted through the fusion—because the gene was antisense in its fusion transcripts (4) or the guides cut outside the part of the gene retained in a fusion (15). In 7 cases, the guides outside the fusion were as depleted as those inside and 5 were dependencies in at least 100 cell lines. Fourteen could not be resolved, nine of them because the dependency was not clearly deeper than rarely required genes cut at the same copy number in the same line. Nine remained open and possible fusion dependencies, led by *TMEM94* in UACC-893 and *C17orf75* in SUM-190PT. Thus fusion partners are more often genes that these lines require, but in most cases the requirement is for the gene itself and not for the fusion.

None of the 52 dependencies on partners of pathognomonic fusions was classified as fusion-independent (35 open; 17 unresolved for lack of copy-number or guide data or, for *BCR::ABL1* in K-562, amplification of the fusion itself). Where guides lay on both sides of a breakpoint, those outside the fusion were depleted in 17 of 18 breast dependencies and in none of 5 pathognomonic partner dependencies (Supplementary Fig. S9B; Supplementary Table S4J). RNA interference, which does not cut DNA^30^, reproduced 21 of 21 assessable pathognomonic partner dependencies and 5 of 11 breast lineage dependencies, but only 4 of 48 other breast dependencies (*FGFR2*, *DLG5*, *FRS2* and *PPM1D*), similar to 28 of 492 tested partners that were not dependencies (Supplementary Fig. S9C). Across all 59 assessable breast dependencies, RNAi support (15%) was no higher than that of expression- and copy-number-matched non-fusion dependencies (15%; p = 0.85).

Consistent with an effect of copy number, the dependency rate of tested partners rose with the copy number at the guide cut sites, from 4% below a relative copy number of 1.5 to 48% at 12 or more (Fig. 5G; Supplementary Table S4K); 33 of the 58 dependencies with a copy-number profile lay at a relative copy number of 3 or more, compared with 81 of 578 other tested partners (57% vs. 14%; OR = 8.1, p = 1.6 × 10⁻¹²; Supplementary Fig. S9D).

Known kinase fusions behaved differently. In cell lines of other lineages, 20 carried an expressed, in-frame fusion that retains the kinase domain of a gene rearranged in our patient cohort (*FGFR2*, *BRAF*, *RAF1*, *ROS1*, *ALK* or *NTRK1*; Fig. 5H; Supplementary Table S4L; of the *NTRK* family, *NTRK2* and *NTRK3* were also rearranged in our patient cohort). Eleven could be tested at the kinase gene or at its partner (7 lines with *NPM1::ALK*, HCC78 and SNU2292 could not, because no *NPM1* guide could be placed or at most a quarter of the guides lay in the retained part). In all 11, guides that cut the part of the gene retained in the fusion were depleted relative to lines without the fusion: at the kinase in all four *FGFR2* lines, whose breakpoint (p.E767) is that of our four patients with an *FGFR2* fusion in tumor RNA-seq, and in the *MBNL1::RAF1* line, where only the *RAF1* guides inside the fusion were depleted; and at the partner where no guide of the kinase cuts the retained part (*EML4::ALK* in the 3 lines tested, *TPM3::NTRK1*, *AGAP3::BRAF* and *GOPC::ROS1*)—a readout that cannot separate the fusion from the function of the partner itself. Copy number at the cut sites was below 3 wherever it could be assessed (7 of the 14 points). Guide depletion at known oncogenic kinase fusions of genes rearranged in metastatic breast cancer is thus seen in other lineages. No breast cancer line carries an expressed one, however, so the kinase fusions of our patients remain untested. Notably one breast line, MFM-223, carries an expressed *FGFR2* rearrangement at the same breakpoint (p.E767) and it is *FGFR2*-dependent.

### ctDNA profiling expands detection of fusion rearrangements and enables clinically actionable assessment in MBC

Across 454 ctDNA-profiled patients with successfully run assays (973 samples; 196 patients with one draw, 139 with two, 85 with three or four and 34 with five or more; Supplementary Fig. S1), fusion events were detected at appreciable frequency and exhibited a heterogeneous, long-tailed architecture (Fig. 6A–B; Supplementary Table S5A, S5B). At the gene level, *ESR1* was the most recurrent fusion gene (45/454; 9.9%). Additional recurrent fusion/large genomic rearrangement (LGR)-involved genes included *PTEN* (17/454; 3.7%), *FGFR1* (13/454; 2.9%), *NRG1* (9/454; 2.0%), and *NTRK3* (7/454; 1.5%). At the cohort level, 25% of patients (115/454) harbored at least one fusion or rearrangement involving a recurrently affected gene (Fig. 6A). Importantly, detection was dependent on ctDNA shedding—rising from 5% of samples with a tumor fraction ≤1% to 47% of samples above 20% (Supplementary Fig. S10A). On serial sampling, *ESR1* rearrangements were present at the first draw in 3.7% of patients but in 9.9% cumulatively (Supplementary Table S5C), and prevalence rose from 6.1% of patients with one successful draw to 20.6% of those with five or more (trend p = 0.002)—indicating that sensitivity for a particular fusion increases with multiple ctDNA draws

**Fig. 6.**
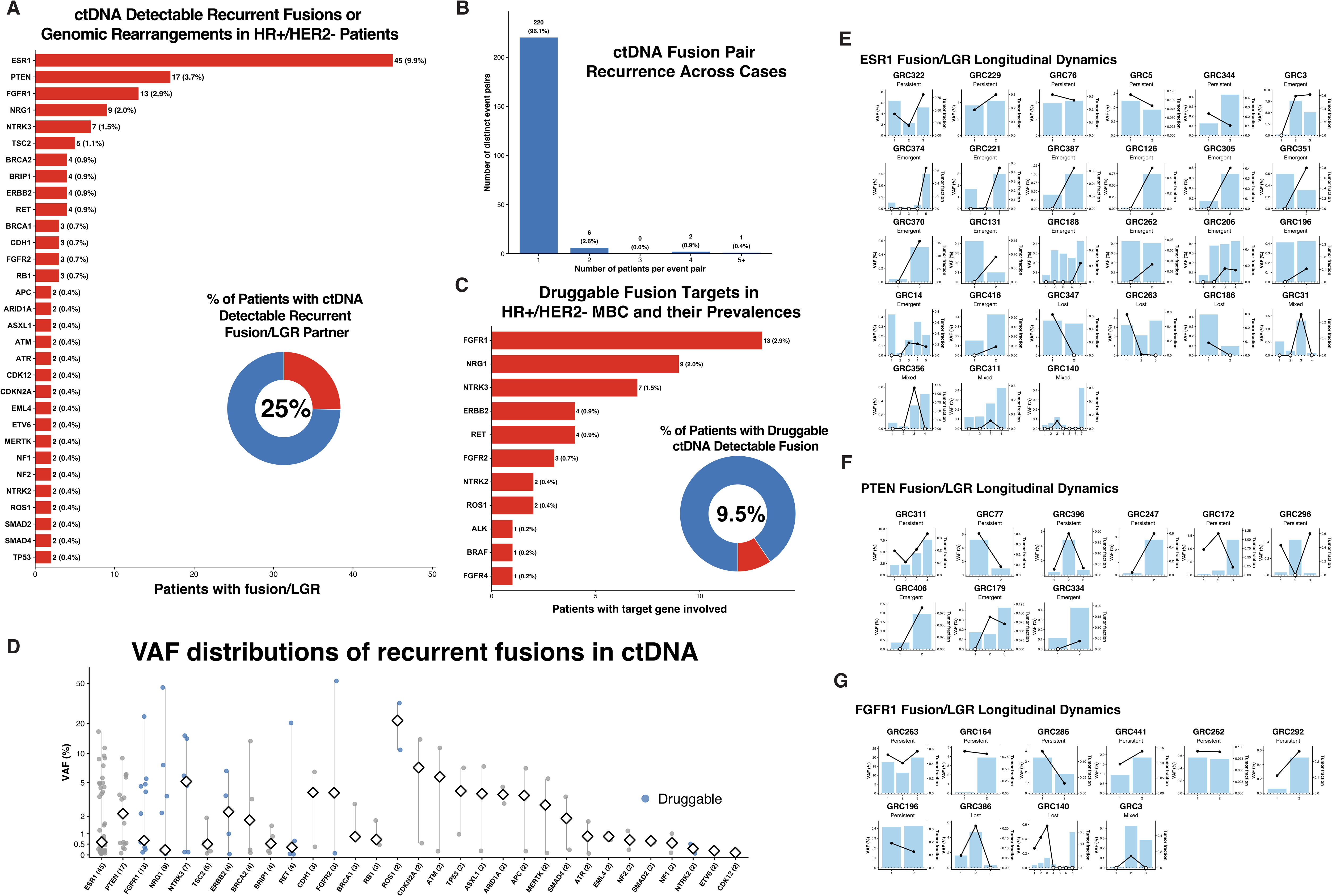
Landscape, prevalence, and longitudinal dynamics of fusions and genomic rearrangements in plasma (ctDNA). **(A)** Prevalence of recurrently rearranged genes in plasma ctDNA from the HR+/HER2− metastatic breast cancer cohort (n = 454). Inset: 25% of patients harbor at least one fusion or rearrangement involving a recurrently rearranged gene. **(B)** Distribution of distinct fusion-pair recurrence across the ctDNA cohort. **(C)** Frequency of potentially druggable fusion targets. Patients are counted for any rearrangement of the gene, irrespective of the partner. Inset: 9.5% of patients harbor a potentially druggable rearrangement detectable in plasma. **(D)** Variant allele fraction (VAF; maximum per patient and gene) distributions of recurrent fusion/LGR genes, stratified by therapeutic relevance (blue = druggable). Diamonds represent the median VAF. **(E–G)** Longitudinal dynamics of top recurrent rearrangements in ctDNA. For each patient and gene with ≥2 evaluable timepoints, rearrangements were categorized as persistent (detected at the first and last draw), emergent (detected at the last but not the first draw), lost (detected at the first but not the last draw), or mixed (detected only at intermediate draws). (E) *ESR1* (27 patients), (F) *PTEN* (9) and (G) *FGFR1* (10). In each plot, bars indicate tumor fraction (TF, right axis) and dot–line traces indicate rearrangement VAF (%, left axis), with filled black points indicating detected rearrangements and open (white) points indicating not detected.

At the resolution of exact event pairs, the distribution was dominated by private (“n-of-1”) events (Fig. 6B): 220/229 (96.1%) event pairs were observed in only a single patient. Despite low recurrence of individual event pairs, ctDNA profiling identified a focused subset of potentially druggable fusion targets (Fig. 6C). When we curated rearrangements involving genes with established or investigational targeted therapies^9,10,31^, we observed events involving *FGFR1*, *NRG1* and *NTRK3*, as well as additional lower-frequency targets including *ERBB2*, *RET, FGFR2, FGFR4, NTRK2*, *ROS1*, *ALK* and *BRAF*. In aggregate, 9.5% of patients (43/454) harbored a potentially druggable rearrangement detectable in plasma. This fell to 5.3% for genes with an approved fusion-directed therapy and to 3.3% after also excluding events with an intergenic partner—which cannot produce a fusion protein as called but may still yield an expressed fusion through complex rearrangement or alternative splicing^32^. *FGFR1* rearrangements also co-occurred with focal *FGFR1* amplification (5 of 13 patients; OR = 5.3, p = 0.009), so amplicon-boundary events probably contribute to that count (Supplementary Table S5D).

We next examined the variant allele fraction (VAF) distribution of recurrent rearrangements to assess their clonal representation (Fig. 6D). Relative to the dominant clone in the same draw— the highest somatic single-nucleotide variant (SNV) or indel VAF—ESR1 rearrangements were the most subclonal of the recurrent events (median clonal fraction 0.06 versus 0.32 for *PTEN*; p = 0.006; Supplementary Fig. S10B; Supplementary Table S5E). *ESR1* rearrangements also frequently co-occurred with *ESR1* ligand-binding domain mutations (29 of 45 rearrangement-positive versus 157 of 409 rearrangement-negative patients; OR = 2.9, p = 0.001; OR = 1.7, 95% CI 0.9–3.4, after adjustment for maximum tumor fraction and number of draws; Supplementary Table S5F)^33,34^, typically at a lower VAF than the mutation in the same draw, consistent with convergent, polyclonal *ESR1*-directed resistance.

Finally, the longitudinal sampling enabled by ctDNA profiling revealed dynamic temporal behavior of fusion rearrangements within individual patients (Fig. 6E–G). *ESR1* fusions most commonly demonstrated emergent patterns (15 of 27 patients with serial draws), consistent with therapy-driven selection and clonal evolution during endocrine treatment. Emergent rearrangements were also more subclonal than persistent ones (median clonal fraction 0.03 versus 0.27; p = 0.009), although not among pairs in which the event would have been detectable at the first draw (p = 0.16). In contrast, rearrangements involving *PTEN* and *FGFR1* more frequently exhibited persistent trajectories across timepoints in a subset of patients (Supplementary Table S5G).

### ESR1 rearrangements predicted to truncate the ligand-binding domain are prevalent in late-line hormone receptor-positive/HER2-negative (HR+/HER2−) MBC and are frequently detected by next-generation ctDNA profiling of breakpoint regions

Using combined tumor RNA-seq and fusion-sensitive ctDNA testing, we identified 60 patients with *ESR1* fusion-positive HR+/HER2− MBC (Fig. 7A; Supplementary Table S6A, S6B; detected by RNA-seq, ctDNA, or both). *ESR1* fusions were detected in 5.3% of patients with luminal (PAM50 luminal A/B) tumors assessed by whole-transcriptome RNA-seq at DFCI (9/169; 14 patients across both RNA-seq cohorts, Fig. 3C) and in 9.9% of HR+/HER2− patients tested by ctDNA (45/454; Supplementary Tables S5B and S6C). This count includes every *ESR1* rearrangement in the research-use report of the assay regardless of orientation, partner or clinical reportability; 9.3% (42/454) of patients had *ESR1* as the 5′ gene with a breakpoint truncating the ligand-binding domain, 38 of them (8.4%) with a partner gene. Eight further patients were identified by clinical Guardant testing who consented for research. Of four patients tested on both platforms, two were positive on both and two in tissue only (Supplementary Table S6D).

**Fig. 7.**
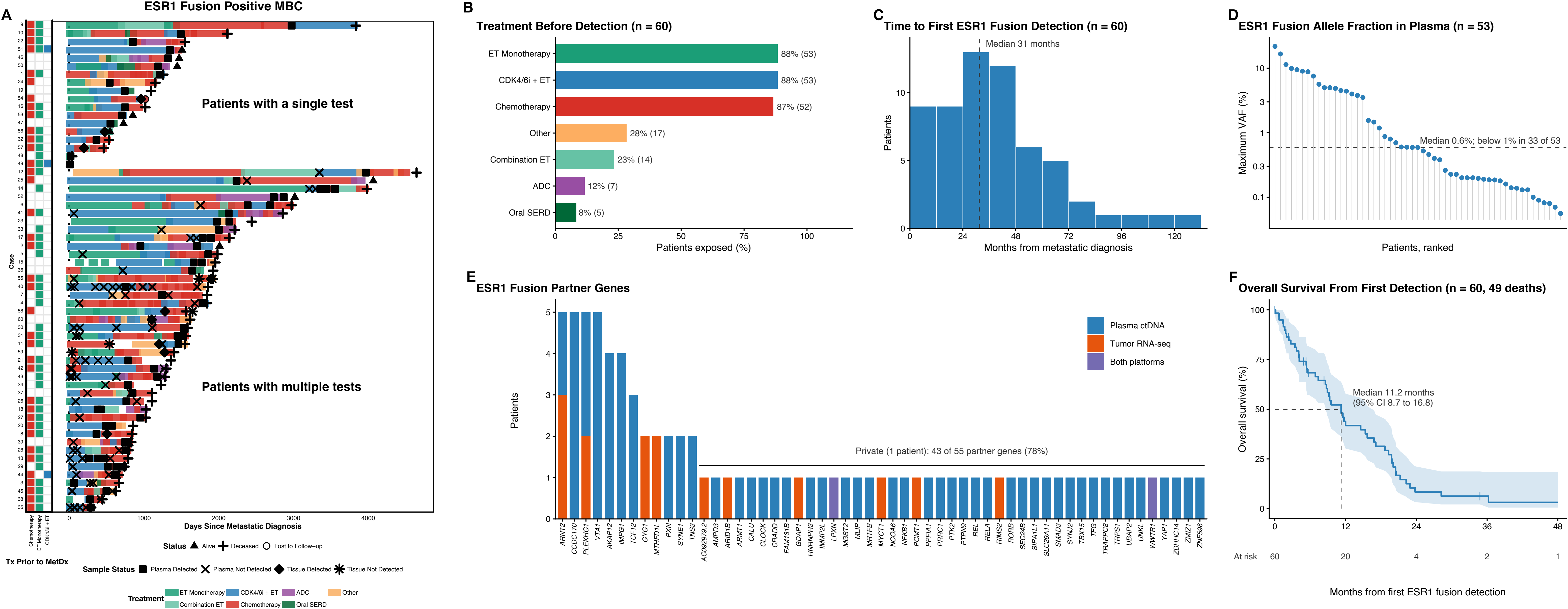
Clinical timing, treatment exposure, partner genes, and descriptive outcomes of ESR1 fusion-positive metastatic breast cancer. **(A)** Swimmer plot of patients with *ESR1* fusion–positive metastatic breast cancer (MBC). Each bar represents an individual patient, with colors denoting systemic therapies. Symbols mark plasma or tissue tests with and without *ESR1* fusion detection and status at last follow-up (alive, deceased, lost to follow-up); x-axis, days since metastatic diagnosis. Left tile plot shows therapy classes received before metastatic diagnosis. **(B)** Regimen classes started before *ESR1* fusion detection in any setting (share of the 60 patients; colors as in A). **(C)** Histogram of the timing of *ESR1* fusion detection relative to metastatic diagnosis, with a median time to detection of 31.4 months (dashed line; N = 60). **(D)** Maximum variant allele fraction (VAF) of *ESR1* fusions in the 53 patients with plasma detection, one point per patient, ranked (log scale; dashed line, median). **(E)** 3′ partner genes of *ESR1* fusions in all 65 fusion-positive patients of the study (the 60 of the cohort and 5 from MichiganCSER), colored by platform of detection. Each partner gene is counted once per patient; intergenic breakpoints, which have no partner gene, are not shown. **(F)** Kaplan–Meier curve of overall survival following *ESR1* fusion detection; median 11.2 months; N = 60; shading, 95% CI; ticks, censored patients.

Clinically, *ESR1* fusion-positive patients were heavily pretreated at the time of first fusion detection (median 5 regimens initiated before detection in any setting, including (neo)adjuvant therapy; range 1–15), and all had prior endocrine exposure, including high rates of CDK4/6 inhibitor exposure and chemotherapy before fusion identification (Fig. 7B). *ESR1* fusions were typically detected late in the metastatic disease course (Fig. 7C)—median 31 months from metastatic diagnosis, a distribution that partly reflects when samples were drawn, and consistent with a model in which *ESR1* fusions emerge as acquired endocrine resistance events under cumulative therapeutic pressure. Consistent with late and often subclonal emergence, *ESR1* fusion allele fractions in ctDNA were low relative to the dominant clone of the same draw (Supplementary Fig. S10B) and spanned a wide range (0.06% to 21.7% maximum VAF per patient among 53 patients with plasma detection) (Fig. 7D).

Genomically, *ESR1* fusions displayed marked partner gene heterogeneity with a small number of recurrent partners alongside a long tail of n-of-1 events (43 of 55 partner genes in a single patient among all 65 fusion-positive patients of the study; Fig. 7E). Among the 60 patients, 45 (75%) had a breakpoint predicted to truncate the ligand-binding domain with a gene partner, 4 (7%) an intergenic breakpoint only, and 11 another or an unassessable configuration (Supplementary Table S6C). Across fusion-positive cases, *ESR1* fusions frequently co-occurred with other *ESR1* alterations (including amplifications and point mutations; Supplementary Fig. S11).

At the transcriptomic level, the DFCI *ESR1* fusion-positive tumors with RNA-level evidence were uniformly classified as luminal B (9/9) and exhibited enrichment of proliferative programs vs. other luminal B classified metastases (n = 7 fusion-positive with an annotated metastatic site vs. 106 fusion-negative)—consistent with an endocrine-escape, hyperproliferative phenotype (Supplementary Fig. S12; Supplementary Table S6E–G). Clinically after fusion detection, median overall survival was 11.2 months (95% CI 8.7–16.8; Fig. 7F; Supplementary Table S6A)—a descriptive estimate without a comparator—and responses to subsequent endocrine-based strategies were limited in this heavily pretreated cohort: post-fusion treatment courses were predominantly chemotherapy (37 patients; 64 regimens; median time on treatment 2.4 months) with shorter durations also observed for combination endocrine regimens and oral selective estrogen receptor degraders (SERDs) in the small numbers treated (Supplementary Table S6H).

## DISCUSSION

Somatic structural variation is a defining feature of breast cancer genomes, yet fusion RNAs and related rearrangements remain under-annotated in MBC. Across cohorts and platforms, fusions were not rare^19,35^—they were common, heterogeneous, and biologically classifiable. Most were private at the exact fusion-pair level, but recurrent patterns emerged at the level of partner genes, functional architectures, and affected pathways. Several complementary observations support the biological relevance of a subset of these events: an excess of in-frame junctions over chance, enrichment of outlier-expressed fusions for in-frame structure and cancer-related genes, and persistence of fusions across metastatic sites and paired biopsies. Together, these findings suggest that limited assay sensitivity and reliance on exact-pair recurrence have contributed to the under-recognition of potentially functional fusions in breast cancer.

A central finding of this study is that most fusion events in MBC are private, or “n-of-1,” at the exact fusion-pair level. At the same time, recurrence emerged clearly at the gene-partner level— with recurrent involvement of *ESR1, NF1, MSI2, FGFR1/2, ERBB2, RPS6KB1*, and other cancer-related genes (Fig. 3A; Supplementary Fig. S13; Supplementary Table S2H). These data argue that recurrence of an exact fusion pair is too stringent a criterion for biological inference. *ESR1* provides a compelling example—with marked partner heterogeneity converging on recurrent truncation of the ligand-binding domain, consistent with selection of a single-gene predominant architecture associated with endocrine-resistance.

Outlier status alone does not establish function. In breast cancer cell lines, 12% of outlier fusions involved a dependent partner—nearly twice the frequency in a matched background. This proportion rose to 38% when a partner was a highly expressed kinase, PI3K/AKT/mTOR pathway member, or transcriptional regulator (a post hoc combination of features). These dependencies, however, tracked copy number at the guide cut sites, were reproduced by RNA interference no more often than dependencies of matched non-fusion genes, and in 44 of 67 cases were fusion-independent. None of the dependencies on a partner of a pathognomonic fusion was, although the tests cannot separate a true fusion dependency from cutting at an amplified locus. Gene-level CRISPR dependency on a fusion partner is therefore not evidence that a private fusion is a driver; in these cell lines it more often marks an amplified locus, where Cas9 cutting itself can reduce fitness^29^. In other lineages, however, the same guide-level readout detects depletion of guides that cut known oncogenic kinase fusions, including *FGFR2* fusions that break at the same site (p.E767) as the *FGFR2* fusions of our patients (Fig. 5H). Two caveats apply. These cell lines do not represent treatment-refractory disease of the modern era, in which the fusion dependency landscape may differ, and genome-scale screens were not designed to test fusions. Dependency is also not required for every therapeutic use of a fusion. For example, RNA-guided nucleases can kill cancer cells upon recognition of a cancer-specific transcript^36^ and a junction carried on an amplicon could also be exploited with nucleic-acid targeting technologies^37,38^.

Our findings also highlight a clinically important class of fusion-associated loss-of-function events affecting tumor suppressor genes. *NF1* provides an example^39,40^ among other fusions that also involved *CDH1, PTEN, KMT2C, RAD51B* and other tumor suppressors (Supplementary Fig. S4A; Supplementary Table S2E), and in plasma, 17% of patients carried a tumor suppressor rearrangement, led by *PTEN, TSC2, BRCA2, BRIP1, BRCA1, CDH1* and *RB1 (*Supplementary Fig. S4B). Our data suggest that rearrangement-based loss of function may be an under-recognized but recurrent mechanism in advanced disease, with potential implications for pathway-directed therapy (PI3K/AKT/mTOR inhibition for *PTEN* and *TSC2* loss), homologous recombination-directed therapy (*BRCA1/2, BRIP1* and *RAD51B*), resistance interpretation (*RB1* loss under CDK4/6 inhibition) and biomarker development.

The ctDNA analyses underscore the translational relevance of these observations by demonstrating the detection of potentially clinically meaningful rearrangements in plasma and enabling longitudinal assessment. Fusion-sensitive ctDNA profiling identified recurrent rearrangements in one-quarter of HR+/HER2− patients and potentially targetable rearrangements in 9.5% (3.3% for approved agents with a gene partner). Serial sampling also revealed distinct temporal patterns—persistent, emergent, and lost—suggesting that different rearrangement classes may occupy different positions within clonal evolution.

Across combined RNA-seq and ctDNA profiling, *ESR1* fusions emerged as the most recurrent rearrangement class in HR+/HER2− MBC and were detected in 9.9% of patients by serial ctDNA and in 5.3% by tissue RNA-seq, in different cohorts. Their biology was highly coherent despite marked partner diversity—with recurrent truncation of the ligand-binding domain, enrichment in luminal B disease, association with hyperproliferative transcriptional programs versus other luminal B classified metastases, and late clinical emergence after extensive endocrine therapy exposure. Together, these observations are consistent with a more prominent role for *ESR1* fusions in acquired endocrine resistance than previously appreciated— although most of these patients also carried an *ESR1* ligand-binding-domain mutation (64% in the ctDNA cohort). We do not, however, establish an independent prognostic effect or distinguish fusion-specific resistance from other mechanisms in heavily pretreated disease. Lastly, as oral SERDs—which bind the ligand-binding domain and are most effective in *ESR1*-mutated disease—become more commonplace in clinical practice, *ESR1* fusions that lack this domain may become a more frequent mechanism of resistance.

The rapid autopsy analyses provide an important biological complement by showing that at least some highly expressed fusion RNAs represent stable, clonally distributed lesions across metastatic sites. In one case, an *ESR1* fusion was detectable across multiple metastatic deposits, consistent with wide dissemination of a fusion-bearing clone. In another, highly expressed fusion RNAs were present in the primary tumor and in all sampled metastases, consistent with early truncal origin and persistence through dissemination and therapy resistance. These findings have direct translational implications. Because fusion RNAs can be both exquisitely tumor-specific and clonally stable across metastatic sites, they may represent unusually attractive targets for emerging therapeutic modalities including nucleic acid-based therapies and neoantigen-directed approaches.

Several limitations should be acknowledged. First, fusion detection from RNA-seq remains dependent on expression level, RNA quality, tumor purity, and algorithm-specific annotations, and some events remain difficult to classify definitively with respect to reading frame or functional consequence. Fusion burden also differed between the two tissue cohorts, which may reflect technical as well as biological differences—although the differences between subtypes were present within each cohort. Second, the tissue and ctDNA cohorts differ in subtype composition and clinical context, limiting direct prevalence comparisons across modalities. Third, DepMap-based dependency analyses do not replace direct mechanistic validation of individual fusions in experimental systems. Moreover, the attribution tests can show a dependency to be fusion-independent but cannot prove a fusion dependence—copy number at the guide cut sites was inferred from neighboring genes, 14 of 67 dependencies could not be resolved, and nine remain open. Fourth, ctDNA identifies genomic breakpoints rather than expressed fusion transcripts—and not all detected rearrangements are necessarily expressed or functional, and because the assay’s intronic probes cover only selected genes, prevalences and gene-level recurrence depend on probe design. Finally, because this was a retrospective discovery-oriented study, prospective studies will be necessary to determine how best to operationalize fusion detection for clinical decision-making.

In summary, our findings establish gene fusions and related rearrangements as common, biologically structured, and clinically relevant features of metastatic breast cancer. Clinical profiling of breast cancer relies largely on DNA panels designed for point mutations and amplifications, which interrogate few fusion breakpoints and cannot measure fusion expression—so most of the events described here go undetected. Rigorous RNA-based fusion detection together with breakpoint-aware ctDNA assays could identify up to one in ten patients whose fusions may be targetable with approved or investigational agents *(FGFR, NRG1, NTRK, ERBB2, RET, ROS1, ALK and BRA*F rearrangements)^9–12,31^, including private, “n-of-1” events that recurrence-based prioritization would overlook. Such profiling could also monitor *ESR1* fusions as an endocrine resistance mechanism that canonical *ESR1* mutation testing does not capture, uncover distinct resistance mechanisms mediated by rearrangement-associated tumor suppressor loss of function, and nominate persistent, tumor-specific fusion junctions as targets for next-generation therapeutics^41,42^.

## METHODS

### Patients and samples

We analyzed whole-transcriptome RNA-seq of frozen metastatic tumor specimens from DFCI (276 samples from 252 patients) and MichiganCSER (190 samples from 171 patients; dbGaP phs000673.v5.p1)^4^ (Supplementary Table S1), and rapid-autopsy cases from the AURORA U.S. Metastatic Breast Cancer Retrospective Project (dbGaP phs002622.v1.p1)^43^ and the University of Pittsburgh Hope for OTHERS program^26^. Plasma ctDNA profiling (Guardant360 Liquid, Guardant Health)^44,45^ was analyzed in all research-cohort patients with HR+/HER2− MBC with at least one successfully sequenced sample (454 patients, 973 samples); all samples were profiled with the same assay, which includes intronic probes for the detection of fusions in selected genes. Use of institutional patient data followed the Declaration of Helsinki and was approved by the Dana-Farber/Harvard Cancer Center Institutional Review Board (DF/HCC Protocol IDs: 05-246, 93-085, 09-204, 11-104, 17-000, 20-000). This was a retrospective, discovery-oriented study, so no randomization, blinding, or formal power calculations were performed.

### Expression and molecular subtype

Transcripts were quantified with Salmon and summarized to genes with tximport (GRCh38, Ensembl v102), normalized with the trimmed mean of M-values (TMM) method in edgeR and expressed as log2(CPM+1). Estrogen receptor (ER) and HER2 status were inferred from *ESR1* and *ERBB2* expression at the density minimum between expression modes, and PAM50 subtypes^46^ were assigned with genefu (pam50.robust) as the modal call across 20 resamplings into ER-balanced background sets (fixed seed).

### Fusion discovery and annotation

Fusions were called with nf-core/rnafusion^47^ (Arriba^48^, FusionCatcher^49^, Pizzly, Squid and STAR-Fusion^50^); candidates supported by at least two callers were re-evaluated with FusionInspector^51^, and fusions seen in a panel of normal RNA-seq samples or in FusionCatcher normal-tissue and artifact catalogs were removed. A fusion RNA was any chimeric transcript joining two different annotated genes; each gene pair was counted once per patient. HCCS fusions required FFPM > 0.10, more than five supporting reads including ≥2 junction reads, and a fusion allelic ratio (FAR_left or FAR_right) > 0.10 (Supplementary Fig. S2), and were collapsed to the highest-FFPM isoform per sample and fusion. Fusions were labeled in-frame if any caller annotated them as in-frame, and partner genes were annotated as OncoKB cancer genes^52^ and kinases (Human Protein Atlas); outlier expression was defined as log2(FFPM+1) ≥ Q3 + 1.5 × IQR across HCCS fusions.

### ctDNA analysis

Somatic fusion and large genomic rearrangement calls from samples passing quality control were summarized per patient, and event pairs were defined by the two partner genes, with intergenic breakpoints kept distinct. All calls in the research-use assay were included, among them events that are not usually clinically reported (i.e. truncations, deletions and rearrangements). Clonal representation was estimated as the rearrangement VAF divided by the highest somatic SNV/indel VAF in the same draw, and longitudinal patterns were classified on draws with tumor fraction > 1%.

### Cancer Dependency Map

We analyzed DepMap Public 26Q1^27,28^ Chronos scores, fusion calls, expression and copy number for 1,140 cell lines (51 breast). For fusions expressed at outlier levels in ≤3 lines, a partner gene was an n-of-1 dependency if (i) its Chronos z-score was < −1.5, (ii) its Chronos score was < −0.5 or its dependency probability was ≥ 0.5, and (iii) it was not pan-essential; pathognomonic fusions served as positive controls. Each tested partner was compared with 1,000 random non-fusion genes from the same cell line matched for expression and copy number, and predictors of dependency were evaluated by logistic regression. To test whether a dependency could be attributed to its fusion, we used breakpoint-level fusion calls, the guide maps and guide-level log fold changes of the Avana and Sanger libraries, and gene-level copy number (DepMap 26Q1). Guides were placed relative to every outlier-expressed fusion of the gene in the line; copy number at the cut sites was read from neighboring genes on each side of the breakpoint and the dependency compared with rarely required genes of the same line at the same copy number; each dependency was assigned to the first applicable category (Supplementary Methods). Amplification was defined as a relative copy number of at least 2 at the gene level and at least 3 at the guide cut sites. RNA interference scores were from DEMETER2^30^. Kinase fusions in other lineages were tested at the kinase gene and at its partner by the depletion of the guides that cut the part retained in the fusion (Supplementary Methods).

### Statistical analysis

Group comparisons used Fisher’s exact, Kruskal–Wallis and Wilcoxon rank-sum tests, with Benjamini–Hochberg adjustment where stated, and fusion burden was related to library size by quasi-Poisson regression. *ESR1* fusion-associated programs were assessed with DESeq2, fgsea on the MSigDB Hallmark collection, and GSVA with limma, and outcomes were summarized with Kaplan–Meier estimates. All tests were two-sided unless stated otherwise. Complete methods are provided in the Supplementary Methods.

## Data availability

Summary sample-level clinical annotations, fusion calls, and expression-derived molecular subtype assignments generated for this study are provided in the Supplementary Tables. Individual-level institutional RNA-seq data from DFCI are not publicly posted due to patient privacy and data use restrictions but may be made available in deidentified form upon reasonable request, subject to approval by the DF/HCC governance processes and applicable IRB protocols. Sequencing data for external cohorts analyzed in this study are available through controlled-access repositories. RNA-seq data and associated metadata from the University of Michigan Clinical Sequencing Exploratory Research (MichiganCSER) cohort are available via dbGaP under accession phs000673.v5.p1, and data from the AURORA U.S. Metastatic Breast Cancer Retrospective Project are available via dbGaP under accession phs002622.v1.p1, subject to dbGaP authorization and data use agreements. DepMap CRISPR (Chronos), fusion, expression, and copy-number data used in this study (DepMap Public 26Q1), including breakpoint-level fusion calls and guide-level log fold changes, are publicly available at depmap.org, as are the DEMETER2 RNA interference scores (v6). De-identified ctDNA fusion and rearrangement calls are provided in Supplementary Table S5. Code that regenerates every figure, table and number in this manuscript from the de-identified input tables will be available upon publication.

## AUTHORS’ CONTRIBUTIONS

Conceptualization (NP, ALT, SO, AVL, DLA, TRG, NUL); resources (NP, DLA, TRG, NUL); formal analysis (NP, ALT, TRG, NUL); supervision (NP, TRG, NUL); funding acquisition (NP, TRG, NUL); investigation, validation, visualization, methodology (all authors); writing - original draft (NP, NUL); writing - review and editing (all authors).

## ACKNOWLEDGMENTS

This work was supported by the Elaine and Eduardo Saverin Foundation, Breast Cancer Research Fund (BCRF), National Comprehensive Cancer Network/Pfizer, the Pan-Mass Challenge, the Pan-Mass Challenge Team Duncan, OOFOS Project Pink, McGuirk Family Fund, and the NCI DF/HCC SPORE in Breast Cancer (P50 CA168504). NP was supported by awards from the American Association for Cancer Research (AACR), Conquer Cancer Foundation of ASCO, Lubin Family Foundation, and the Susan G. Komen Foundation. The research funders played no direct role in the design of this study. The authors would like to thank the patients who contributed samples and their time to help make this study possible. AI large language models and tools (*OpenAI’s ChatGPT, Anthropic’s Claude*) were used to assist with manuscript preparation to improve clarity and organize text as well as agentic code cleanup and generation. All scientific content, interpretations, and conclusions were reviewed and verified by the authors—who take full responsibility for the accuracy of the manuscript.

