## Supplemental Methods for "Fusion genes are common, ctDNA-detectable drivers of resistance, and n-of-1 amplification-related CRISPR dependencies in breast cancer"

***Institutional Review Board (IRB), Cohorts, and Inclusion Criteria.*** This study integrated RNA sequencing (RNA-seq), extracted ctDNA, and clinical annotation from multiple breast cancer cohorts, including institutional and controlled-access datasets. Use of institutional patient data was conducted in accordance with the Declaration of Helsinki and was approved by the Dana-Farber/Harvard Cancer Center Institutional Review Board under existing protocols (DF/HCC Protocol IDs: 05-246, 93-085, 09-204, 11-104, 17-000, 20-000). The institutional dataset consisted of research RNA-seq performed at Dana-Farber Cancer Institute (DFCI)—comprising 276 tumor samples from 252 unique patients. Analyses were restricted to metastatic tumor specimens and sequencing-based analyses were conducted on frozen tumor specimens to ensure consistency in RNA quality and to maximize fusion calling sensitivity. The RNA-seq discovery cohort also included data from the University of Michigan Clinical Sequencing Exploratory Research (MichiganCSER) cohort (190 breast cancer recurrences from 171 patients; dbGaP accession phs000673.v5.p1)^1^. MichiganCSER also included normal tissue specimens, which were processed using the same fusion detection workflow and used as an internal normal reference to support filtering of non-somatic or likely artifactual fusions observed in non-tumor samples. Additional controlled-access metastatic breast cancer RNA-seq data were obtained from the AURORA U.S. Metastatic Breast Cancer Retrospective Project (dbGaP accession phs002622.v1.p1)^2^—particularly from rapid autopsy cases. An *ESR1::ARNT2* fusion in a patient of the University of Pittsburgh Hope for OTHERS rapid autopsy program^3^ was assessed by RT-PCR across metastatic sites. To contextualize findings in cancer cell models, fusion calls, gene expression, copy-number and CRISPR data for cancer cell lines were obtained from the Cancer Dependency Map (DepMap Public 26Q1), which incorporates the Cancer Cell Line Encyclopedia (CCLE)^4^. In summary, this was a retrospective, discovery-oriented genomics study so no randomization, blinding, or formal power calculations were performed. Sample- and case-level clinical annotations were harmonized within each cohort when available (Supplementary Table S1). Because receptor status was incomplete or unavailable for a large proportion of cases, and to ensure consistency, tumor receptor status was inferred directly from RNA-seq gene expression—including assignment of intrinsic molecular subtype using the PAM50 based classifier as described below. Regarding circulating tumor DNA (ctDNA), plasma-based genomic profiling was performed in 454 patients with hormone receptor–positive, HER2-negative (HR+/HER2−) metastatic breast cancer using a fusion-sensitive, hybrid-capture next-generation sequencing assay (Guardant360 Liquid, Guardant Health)^5,6^; described further below. Deidentified genomic results were linked to clinical annotations for research analyses under the aforementioned approved institutional protocols. The ctDNA cohort was enriched for patients with heavily pretreated, endocrine-refractory disease, complementing the tissue-based RNA-seq cohorts.

***RNA-sequencing.*** Bulk RNA from the DFCI cohort was profiled from frozen tumor specimens using Illumina TruSeq stranded paired-end RNA sequencing. Sequencing was performed predominantly using 101 bp paired-end reads; Salmon assigned a median of 34.9 million reads per library in the DFCI cohort (IQR 26.1–46.9 million) and 44.0 million in the MichiganCSER cohort (IQR 36.3–48.8 million). Sequencing quality was assessed using standard RNA-seq metrics including read distribution across coding, intronic, and intergenic regions, ribosomal content, and transcript strand specificity.

***RNA-sequencing expression analysis and PAM50 assignments.*** Transcript abundance was quantified from paired-end RNA-seq data using Salmon (v1.9.0)^7^ with GC- and Seq-Bias corrections and summarized to gene-level expression counts using tximport^8^ with Ensembl reference (GRCh38/Ensembl v102). Gene-level counts were normalized with the trimmed mean of M-values (TMM) method in edgeR^9,10^, and normalized expression values were computed as log2-transformed counts per million (log2(CPM+1)). Estrogen receptor (ER) and HER2 expression status were inferred from RNA-seq expression levels of *ESR1* and *ERBB2*, respectively, using cutoffs derived from the observed expression distributions by identifying the minimum density point between expression modes; samples were classified as positive or negative based on whether expression exceeded the inferred cutoffs. PAM50 intrinsic molecular subtypes were assigned using the genefu R package^11^ and published PAM50 classifier models^12^. Expression values for PAM50 genes were extracted from the normalized log2CPM matrix and mapped from Ensembl identifiers to HGNC gene symbols using the Ensembl v102 annotation, with gene symbols harmonized to match model requirements. To improve robustness of subtype assignment in the absence of a fixed reference set, PAM50 calling was performed using a repeated resampling strategy. For each query sample, molecular subtyping was repeated across 20 iterations, each time embedding the query sample into a randomly selected background set of approximately ER-balanced samples drawn from inferred ER-positive and ER-negative groups. The final PAM50 subtype call was defined as the mode across these iterations (genefu molecular.subtyping with the pam50.robust model, i.e. robust gene-wise rescaling; background sets of six inferred ER-positive and seven ER-negative samples; random seed fixed at 42). The subtype of a patient was the most frequent non-normal-like call across the patient’s biopsies; the 8 patients whose biopsies were all normal-like were excluded from patient-level analyses (analysis set, 415 patients; Supplementary Fig. S1). Transcriptional programs associated with *ESR1* fusions were assessed in DFCI Luminal B tumors with an annotated metastatic site: differential expression between *ESR1* fusion-positive and -negative tumors was estimated with DESeq2^13^ (design ~ metastatic site + *ESR1* fusion status; genes with ≥10 counts), gene-set enrichment analysis of the MSigDB Hallmark collection^14^ was run on the DESeq2 Wald statistic with fgsea^15^, and single-sample gene-set variation analysis (GSVA^16^, Gaussian kernel) of the Hallmark collection was computed on the TMM-normalized log2(CPM+1) matrix and compared between groups with limma^17^ under the same design.

***RNA-seq fusion discovery, filtering, and annotation.*** Gene fusions were identified from RNA-sequencing data using the nf-core/rnafusion workflow^18^ (v2.1.0; executed with Nextflow v22.10.2)—which integrates multiple fusion detection algorithms including Arriba^19^, FusionCatcher^20^, Pizzly, Squid, and STAR-Fusion^21^ (v1.10.1). Fusion candidates supported by at least two callers were aggregated with FusionReport (v2.1.5) and subsequently evaluated using FusionInspector^22^ (via STAR-Fusion), which performs supervised realignment to the reference genome and fusion contigs to refine breakpoint models and quantify fusion support using junction and spanning reads (reported as fusion fragments per million, FFPM). All analyses with RNA-seq data used the GRCh38 human reference genome with Ensembl annotation (v102). Key tool versions included STAR v2.7.10a^23^, Samtools v1.15.1, FastQC v0.11.9, and Kallisto v0.46.2. To reduce recurrent technical artifacts and non-tumor fusion events, a panel of normal RNA-seq samples processed through the same workflow was used as an internal reference; fusions observed in this normal panel were excluded. A fusion RNA was any chimeric transcript joining two different annotated genes, irrespective of reading frame or coding potential; each gene pair was counted once per patient, and rearrangements that produce no chimeric transcript (for example enhancer hijacking) or lie within a single gene are not captured. Additional filtering was performed using curated resources from the FusionCatcher database to remove gene partners and fusion patterns frequently observed in normal tissues or known to represent recurrent artifacts, enriching for cancer-specific events (e.g., fusions found in GTEx, BodyMap, HPA, readthrough, and other curated non-cancer categories; FusionCatcher labels gtex, bodymap2, hpa, non_cancer_tissues, 1000genomes, cacg, banned and readthrough); one recurrent call between paralogous genes (*YAF2::RYBP*, an identical junction in seven patients supported by junction reads only and called by STAR-Fusion alone) was excluded as an alignment artifact. For downstream landscape analyses, we defined a high-confidence subset of fusions using expression thresholds. Candidate fusions were required to meet minimum expression and support criteria (FFPM > 0.10, >5 total supporting reads [junction + spanning] including ≥2 junction reads, and fusion allelic ratio FAR_left > 0.10 or FAR_right > 0.10 to exclude trans-splicing events from highly expressed gene partners; Supplementary Fig. S2). To reduce redundancy arising from multiple isoforms or multiple representations of the same fusion event, calls were collapsed at the sample × fusion level by retaining the highest-FFPM isoform per fusion per sample. To generate a final annotated fusion table, caller-derived annotations were integrated from STAR-Fusion, FusionCatcher, and Arriba—including predicted coding effects/reading frame, breakpoint sequence information, confidence calls, and retained protein domain annotations where available. Fusion events were labeled in-frame if any caller annotated the fusion as in-frame, and were flagged as involving an OncoKB cancer gene if either fusion partner appeared in an OncoKB-derived cancer gene list^24^. A kinase fusion designation was assigned using Human Protein Atlas annotations^25^. Reading frame was further assessed for fusions joined at reference splice sites with a STAR-Fusion frame call and compared, with an exact binomial test, with the in-frame fraction expected from random joining of exon boundaries, computed from the coding phases of the internal exon boundaries of one protein-coding transcript per gene (longest coding sequence; Ensembl 102) (Supplementary Table S3). Filtered fusion calls were subsequently merged with harmonized clinical metadata (including inferred ER/HER2 status and PAM50 subtype) for cohort-level summaries, subtype-stratified analyses, and visualization of the fusion landscape. For patients with multiple metastatic biopsies, fusion burden was defined at the case level as the number of unique HCCS fusion events detected across all available samples from that patient (Supplementary Table S2). Outlier-expressed fusions were defined as fusion isoforms with log2(FFPM + 1) at or above the upper Tukey fence (Q3 + 1.5 × IQR) of all HCCS fusion isoforms (1.67, approximately 2.2 FFPM). Sensitivity analyses related fusion burden to per-sample library size (Spearman correlation; quasi-Poisson regression on log10 library size, PAM50 subtype and cohort), excluded libraries with fewer than 5 million assigned reads or read-through-like events (same chromosome and strand, 5′ gene upstream of the 3′ gene, ≤1 Mb apart), and varied the outlier-expression definition (fence applied to collapsed isoforms or to the patient-level universe, Q3 + 3 × IQR, and the top 20%, 10% and 5% of events). Structural classes were assigned from breakpoint chromosomes, strands and positions, and the intrachromosomal fraction was compared with that expected from random pairing of expressed genes (mean log2[CPM+1] ≥ 1). Amplicon-associated fusions were defined as events with a breakpoint (GRCh38) within 8p11–p12 (chr8:36.0–43.5 Mb), 11q13 (chr11:69.0–78.5 Mb), 17q12 (chr17:39.3–40.4 Mb), 17q22–q23 (chr17:57.0–64.0 Mb) or 20q13 (chr20:47.0–58.0 Mb), with the expected share taken as the fraction of Ensembl v102 protein-coding genes in these windows (Supplementary Table S3). Partner genes without the OncoKB selection (Supplementary Fig. S13): every gene involved in at least 6 patients was shown by PAM50 subtype; two genes whose fusion with each other accounted for at least 80% of the patients of each gene (in at least 4 patients) were one row, written 5′::3′ in the orientation seen most often; enrichment of a row in a subtype was tested against the other patients (one-sided Fisher’s exact test) with Benjamini–Hochberg correction over all rows in at least 4 patients and the four subtypes, and q < 0.25 counted as enriched.

***Reading-frame, selection and cohort controls for RNA-seq fusions.*** Reading frame. Each frame-assessable event (reference splice sites with a STAR-Fusion frame call; n = 1,678) was mapped to the internal coding-sequence exon boundaries of Ensembl 102 protein-coding transcripts; donor phase is the cumulative coding length modulo 3 at the 5′ boundary and acceptor phase the coding length before the 3′ exon modulo 3, and an event is in-frame when they are equal (longest-coding-sequence transcript; any transcript pair as a sensitivity rule). The chance in-frame fraction was estimated from genome-wide boundary phases, by 10,000 permutations of acceptor phases among events (each side keeps its observed phase composition) and by the gene-specific expectation Σk f5(k)·f3(k) with an exact Poisson-binomial tail. The in-frame fraction was also computed under a two-caller consensus (STAR-Fusion, FusionCatcher, Arriba) and an any-caller rule, and all 3,965 events were partitioned by splice type and STAR-Fusion record. For nonsense-mediated decay, log2(FFPM + 1) was regressed on frame status, TMM log2 CPM of both partner genes and cohort with patient-clustered robust errors, and the in-frame share was tabulated by FFPM decile. Autopsy fusions. Breakpoints, biotypes, cytobands, exon-phase frame, per-site FFPM and HCCS status were tabulated for the four fusions detected in the primary tumor and every metastasis of the autopsy case; no DNA copy number was available. Paired lesions. HCCS and outlier fusion sets were compared across biopsies of the same patient (34 patients, 77 biopsies), and fusions not shared were checked against the unfiltered FusionInspector candidate table. Amplicons. Breakpoints (GRCh38) were assigned to the five amplicon windows (8p11–p12, 11q13, 17q12, 17q22–q23, 20q13); partner recurrence was counted per gene overall, after removing events with an amplicon breakpoint, and for genes whose own breakpoint lies in a window; the Fisher tests of outlier versus non-outlier events were repeated within amplicon and non-amplicon events, and logistic models (feature ~ outlier status + amplicon event [+ cohort]) used patient-clustered robust errors. Cohorts and denominators. Prevalence by cohort has Wilson confidence intervals and Fisher tests; burden was compared by Wilcoxon and Kruskal–Wallis tests and by quasi-Poisson models of biopsy-level counts with log10 Salmon library size, PAM50 subtype and cohort and patient-clustered errors; the outlier fence (Q3 + 1.5 × IQR of log2[FFPM + 1]) was re-derived within each cohort. No tumor-purity estimate was available; an expression-based stromal and immune proxy (Hallmark EMT and allograft-rejection scores) served as a sensitivity covariate. HCCS positivity was computed per biopsy and per patient under alternative denominators.

***ctDNA sequencing and plasma sample processing.*** Peripheral plasma samples were collected for circulating tumor DNA (ctDNA) analysis using standard clinical procedures. ctDNA profiling was performed with the Guardant360 Liquid platform (Guardant Health)^5,6^, a hybrid-capture next-generation sequencing assay covering >740 cancer-associated genes; all plasma samples in this study were profiled with this assay, which includes intronic probes for the detection of fusions in selected genes. Somatic alterations, including structural rearrangements/fusions, were identified using the assay’s proprietary bioinformatics pipeline. Fusion/rearrangement calls were annotated and integrated with clinical data for downstream analyses. All fusion and large genomic rearrangement calls in the research-use report of the assay were included, among them events that are not clinically reported (truncations, deletions and rearrangements). All research-cohort patients with at least one successfully sequenced plasma sample were included (454 patients, 973 samples). Somatic fusion and large genomic rearrangement (LGR) calls from samples passing quality control were analyzed together; gene-level prevalence was computed per patient, and event pairs were defined by the two partner genes, with intergenic breakpoints kept distinct by genomic position. Clonal representation was estimated per draw as the rearrangement variant allele fraction (VAF) divided by the highest somatic single-nucleotide variant (SNV) or indel VAF in the same draw, using each patient’s highest-VAF draw with tumor fraction above 1%; groups were compared with Kruskal–Wallis and Wilcoxon rank-sum tests. *ESR1* ligand-binding-domain hotspot mutations (E380, V422, G442, S463, L469, V534, P535, L536, Y537, D538) were taken from the same assays. Longitudinal patterns were classified per patient and gene across draws with tumor fraction above 1%: persistent (detected at the first and last draw), emergent (detected at the last but not the first draw), lost (detected at the first but not the last draw), or mixed (detected only at intermediate draws). The *ESR1* fusion-positive cohort comprised all patients with an *ESR1* fusion detected by tissue RNA-seq (DFCI), by plasma ctDNA in the research cohort, or by clinical Guardant testing (60 patients). Systemic regimens were grouped into classes (endocrine monotherapy, combination endocrine therapy, CDK4/6 inhibitor plus endocrine therapy, oral selective estrogen receptor degrader [SERD], chemotherapy, antibody–drug conjugate, other); prior therapy was counted as regimens initiated (Results) or completed (Supplementary Table S6H) before first fusion detection, in any setting. Time on treatment and time to next treatment were computed for regimens started after detection.

***ctDNA sensitivity analyses and ESR1 clinical analyses.*** Genes with approved or investigational fusion-directed therapies were assigned to tiers (approved: *NTRK1–3*, *RET*, *ALK*, *ROS1*, *NRG1*; investigational: *FGFR1–3*, *BRAF*, *EGFR*; no established fusion-directed therapy: *ERBB2*, *FGFR4*), and every event was classified by its partner as genic, intergenic (IGR) or intragenic; patient counts are given for any partner and for genic partners. Co-occurrence of a rearrangement with a somatic amplification call of the same gene was tested by Fisher’s exact test, and detection by tumor fraction and *ESR1* rearrangement prevalence by number of successful draws by chi-square tests for trend. Co-occurrence of *ESR1* rearrangements with ligand-binding-domain hotspot mutations was tested by Fisher’s exact test in all patients and in patients with at least one draw above 5% and 10% tumor fraction, and by logistic regression of rearrangement status on mutation status adjusted for log10 maximum tumor fraction and number of draws. Emergent and persistent patterns (*ESR1*, *PTEN*, *FGFR1*; draws above 1% tumor fraction) were re-examined in informative pairs only (expected first-draw VAF, the last-draw VAF multiplied by the ratio of first-draw to last-draw tumor fraction, at or above the 5th percentile of detected rearrangement VAFs, 0.08%), at first-draw tumor fractions above 5% and 10%, and with patient-clustered bootstrap intervals (2,000 resamples) for the difference in median clonal fraction; emergent and persistent proportions were compared by Fisher’s exact test. For the *ESR1* cohort, patients were assigned to one ascertainment route (research ctDNA, clinical Guardant testing or RNA-seq tissue; the two patients detected on both platforms count as research ctDNA). Times are days from metastatic diagnosis, shown in months, with medians and interquartile ranges; Kruskal–Wallis and Wilcoxon tests are exploratory. Orientation of plasma events used the assay’s downstream-gene field, with the direction field filling missing values (concordant in all 75 calls reporting both); an *ESR1* 5′ breakpoint before the last exon (exon 10) was called ligand-binding-domain-truncating, and RNA frame was in-frame if any caller dictated so. Survival is described by Kaplan–Meier estimates with 95% confidence intervals and follow-up by the reverse Kaplan–Meier method.

***Cancer Dependency Map integration and CRISPR dependency analysis.*** CRISPR loss-of-function viability data (Chronos gene effect scores and dependency probabilities), fusion RNA calls with FFPM quantification, gene expression profiles (log2[transcripts per million (TPM) + 1]), whole-genome sequencing copy number estimates, and cell line metadata were obtained from the Cancer Dependency Map (DepMap Public 26Q1)^26,27^. Analyses were restricted to the default model entry per cell line and to the 1,140 cell lines with both fusion and CRISPR data (51 breast). Chronos scores were z-scored per gene across these 1,140 lines; genes classified as pan-essential (Chronos score < −0.5 in ≥90% of lines) were excluded. Outlier fusion expression in cell lines was defined with the same Tukey-fence approach used in the patient cohort, applied to the DepMap FFPM distribution (FFPM ≥ Q3 + 1.5×IQR = 1.02). For fusions expressed at outlier levels in ≤3 cell lines, a partner gene in the fusion-positive line was called an n-of-1 fusion dependency if (i) its Chronos z-score was < −1.5, (ii) its Chronos score was < −0.5 or its probability of dependency was ≥ 0.5, and (iii) it was not pan-essential. Pathognomonic fusions (*EWSR1::FLI1*, *BCR::ABL1*, *PML::RARA*, *PAX3::FOXO1*, *PAX7::FOXO1*, *SS18::SSX1* and *SS18::SSX2*, matched in either orientation) served as positive controls: their FFPM was compared with that of all other fusion events, and the Chronos scores of both partners in lines carrying the fusion at or above the threshold (any annotated lineage) with those of fusion-negative lines of the disease lineages, excluding lines with another pathognomonic fusion of the same gene (one-sided Wilcoxon rank-sum test). To estimate the background expected for highly expressed or amplified genes, each tested partner was replaced 1,000 times by a non-fusion, non-pan-essential gene from the same cell line matched for expression (±0.5 log2(TPM+1)) and relative copy number (±0.5 log2), with windows widened stepwise when fewer than 20 candidates were available. Per fusion (fusion × cell line), the proportion with at least one dependent partner was compared with the matched-background expectation 1 − Π(1 − q) over its tested partners, where q is the probability that a partner’s matched gene is a dependency. Amplified dependencies (relative copy number ≥ 2) were classified as exceeding a copy-number effect when deeper than ≥95% of their matched genes. Features predicting dependency among all tested breast partner–cell line pairs were defined from cell-line data and gene annotation only (partner expression, fusion FFPM, and kinase, PI3K/AKT/mTOR, or transcription factor/nuclear receptor class from GO, MSigDB Hallmark, and Reactome) and evaluated by logistic regression adjusted for partner expression and copy-number amplification (in the pairs with copy-number profiles). The same features were tested in the cell lines of all other lineages as a replication set (logistic regression with lineage as a covariate). Overlap with patient tumors compared dependency genes with tested non-dependency partners for outlier-expressed fusion partner status in the patient RNA-seq cohort (Fisher’s exact test).

***Robustness of the dependency analyses.*** Each dependency was also scored against the other breast lines of the same receptor subtype (DepMap ModelSubtypeFeatures; at least 5 lines) and called a lineage dependency when the gene was a dependency (Chronos < −0.5) in more than half of them. Variants of the matched-background enrichment were computed with the primary candidate pools and random stream and applied identically to observed and drawn genes: exclusion of lineage dependencies, dependency defined on a leave-one-out within-subtype z-score scale (all-breast scale when the subtype is unannotated), exclusion of KPL-1 (an MCF-7 derivative) and exclusion of possible copy-number effects (amplified and not deeper than 95% of matched genes); permutation p = (draws at least as large as observed + 1)/1,001. For the patient overlap of Fig. 5A, comparators were re-weighted by logistic regression on mean breast-line expression and log2 copy number and by optimal 1:1 and 1:3 matching without replacement, and the tests were repeated excluding genes within the five amplicons and on chromosome 17.

***Attribution of dependencies to fusions; FGFR2 and kinase fusions.*** For each dependency (partner gene × cell line) we asked whether gene-level CRISPR data could attribute it to a fusion. Fusion calls with breakpoints, the direction and strand of each partner, reading frame and rearrangement type were taken from the DepMap 26Q1 Arriba output; a fusion counted when its FFPM in the filtered fusion table was at or above the outlier threshold (1.02), and all such fusions of the gene in the line were considered, including other partners and reciprocal transcripts. Guides were those of the libraries that screened the line (Avana, Sanger KY; screen map), restricted to guides used by Chronos that align once. A guide was inside a fusion when it lay in the part of the gene retained in at least one fusion in which the gene is in sense orientation. Guide depletion was the log fold change on a per-replicate robust scale (median 0, MAD 1 from every 60th guide of the library) minus the median of the same guide in all other screens of that library. Because the gene-level copy number of a fusion partner averages across its breakpoint, copy number on each side of the breakpoint was the median relative copy number of up to three nearest other genes within 300 kb, and the cut-site value was taken from the side on which the guides lay (the guide-weighted mean of the two sides when guides lay on both, and the gene-level value when no breakpoint or neighboring gene was available). The reference for the fitness cost of cutting was the set of genes of the same line that are dependencies in fewer than 2% of all lines and lie within 0.3 log2 units of that copy number. Each dependency was assigned to the first category that applied: lineage dependency (above); gene antisense in every fusion; at most one quarter of guides inside a fusion; with at least two guides on each side, guides depleted only inside the fusion (inside ≤ −0.5, outside > −0.5) without a copy-number explanation, which supports a fusion-specific effect, or guides outside equally depleted (≤ −0.5 and at least half the inside depletion); cut-site relative copy number ≥ 3 without an excess of at least 0.5 Chronos units over the reference (share of reference genes as deep ≤ 0.1, at least 9 reference genes), not separable from cutting; dependency in at least 100 lines with the line not among the ten most dependent; dependency in at least half of three or more lines with the gene equally amplified and no fusion of it; guide positions or copy number not available; otherwise open. Lineage dependency, antisense gene, at most one quarter of guides inside a fusion, guides outside equally depleted, common dependency and the same dependency without the fusion are fusion-independent: a test shows that the depletion does not depend on the fusion; not separable from cutting and missing guide or copy-number data are unresolved. The same tests were applied to the dependencies on partners of the pathognomonic fusions, without the lineage rule. RNA interference used DEMETER2 scores^28^; a dependency was supported when its z-score across screened lines was below −1.5. *FGFR2* dependency (Chronos < −0.5) was compared between all CRISPR-screened cell lines of any lineage with and without an outlier-expressed *FGFR2* fusion (FFPM ≥ 1.02) by Fisher’s exact test. Kinase fusions (Fig. 5H): lines with an in-frame fusion of high or medium Arriba confidence, expressed at or above the outlier threshold, in which a kinase gene rearranged in the patients (*FGFR1–3*, *BRAF*, *RAF1*, *NTRK1–3*, *RET*, *ROS1*, *ALK*, *ERBB2*, *EGFR*) is the 3′ partner, or *FGFR2* is the 5′ partner with the breakpoint at or beyond p.E767 (chr10:121,483,698, GRCh38), were taken to retain the kinase domain; retention was inferred from this orientation and not checked against domain coordinates. Guides of the kinase gene and of its partner were placed inside or outside the retained part as above, an end was tested when more than a quarter of its guides lay in the retained part, and the value of a line was the mean depletion of the inside guides over replicates and libraries, centered on the median of the lines without the fusion; inside guides depleted by at least 0.5 counted as depleted. Patients with a fusion involving the gene were counted from the HCCS fusion RNAs of the tumor RNA-seq cohorts (415 patients) and from the fusion and rearrangement calls of the plasma ctDNA cohort (454 patients).

***Software and reproducibility.*** All analyses were run in R 4.6.0 with package versions locked in renv.lock of the analysis repository (for example DESeq2 1.52.0, edgeR 4.10.5, genefu 2.44.0, fgsea 1.38.0, GSVA 2.6.12, limma 3.68.5, survival 3.8-6, msigdbr 26.1.1, ensembldb 2.36.1 with EnsDb v102); the pipeline is a targets workflow and every step reruns when its script, configuration or input checksums change. Random seeds are fixed (42 unless stated), permutation and bootstrap iteration counts are given with each analysis, and results do not depend on the number of parallel workers. The DepMap Public 26Q1 files used were CRISPRGeneEffect, CRISPRGeneDependency, OmicsFusionFiltered, OmicsCNGeneWGS, OmicsExpressionTPMLogp1HumanProteinCodingGenes and Model, and for the attribution analysis OmicsFusionFilteredSupplementary (Arriba calls with breakpoints), AvanaGuideMap, KYGuideMap, AvanaLogfoldChange, KYLogfoldChange, ScreenSequenceMap and ScreenGeneEffect, with the DEMETER2 v6 gene dependency scores (checksums recorded with the analysis code).
