## Supplemental Figures for "Fusion genes are common, ctDNA-detectable drivers of resistance, and n-of-1 amplification-related CRISPR dependencies in breast cancer"

### Supplementary Figure S1. Patients, samples and cell lines in each analysis.

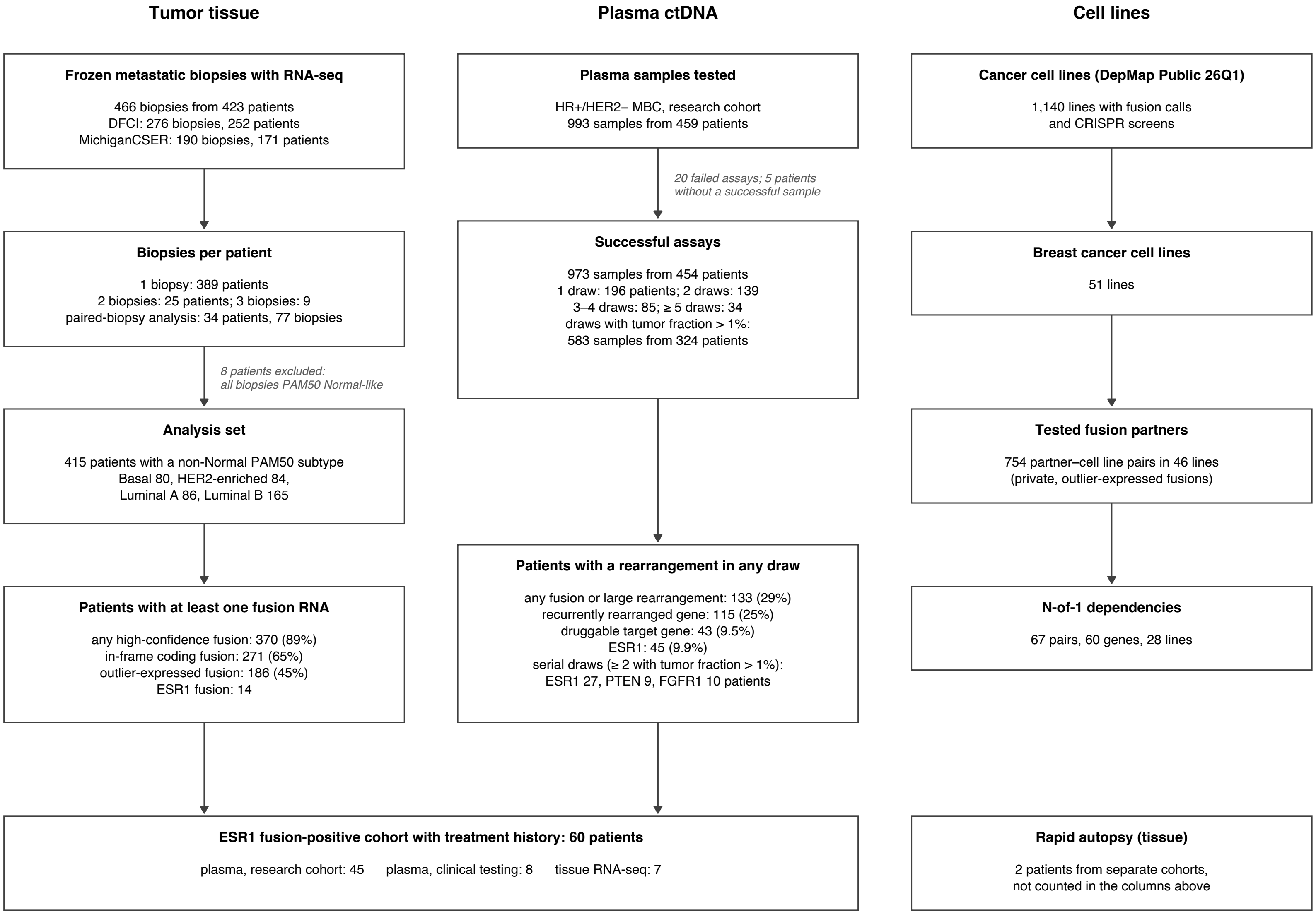


Patients and samples through the study, one column per data stream. Tumor tissue: frozen metastatic biopsies with RNA-seq, biopsies per patient, the patients excluded from patient-level estimates, and patients with at least one fusion RNA under three definitions (percentages of the 415 patients of the analysis set). Plasma ctDNA: samples tested, successful assays with the number of draws per patient, and patients with a rearrangement in any draw. Cell lines: DepMap lines with fusion calls and CRISPR screens, the tested fusion partner–cell line pairs and the n-of-1 dependencies among them. Bottom: the 60 patients of the ESR1 fusion-positive cohort by route of ascertainment (patients positive in tissue and plasma are counted under plasma; MichiganCSER patients are not part of this cohort), and the rapid-autopsy patients, who come from separate cohorts. Supplementary Tables S1, S3, S5 and S6.

### Supplementary Figure S2. Expression metrics of candidate fusion RNAs and the high-confidence thresholds.

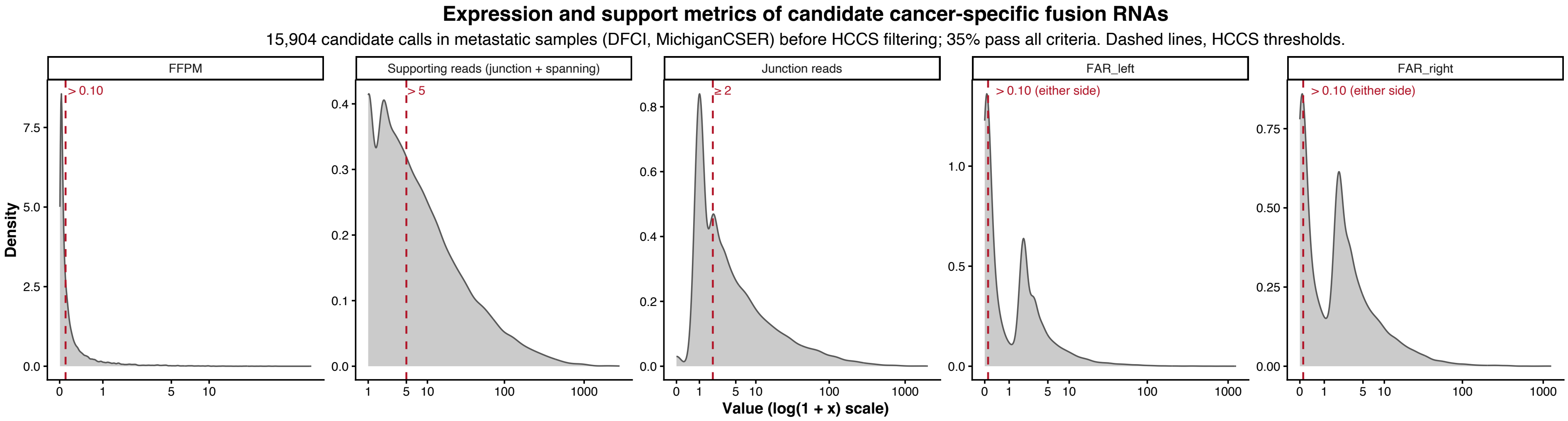



Density of fusion fragments per million (FFPM), supporting reads (junction + spanning), junction reads and the fusion allelic ratios (FAR_left, FAR_right) of the 15,904 candidate FusionInspector calls before high-confidence filtering (log(1 + x) scale). Dashed lines, the high-confidence, cancer-specific (HCCS) criteria: FFPM > 0.10, > 5 supporting reads including ≥ 2 junction reads, and FAR_left or FAR_right > 0.10; 35% of candidate calls meet all of them. Supplementary Table S2A.

### Supplementary Figure S3. Genomic architecture of HCCS fusion RNAs.

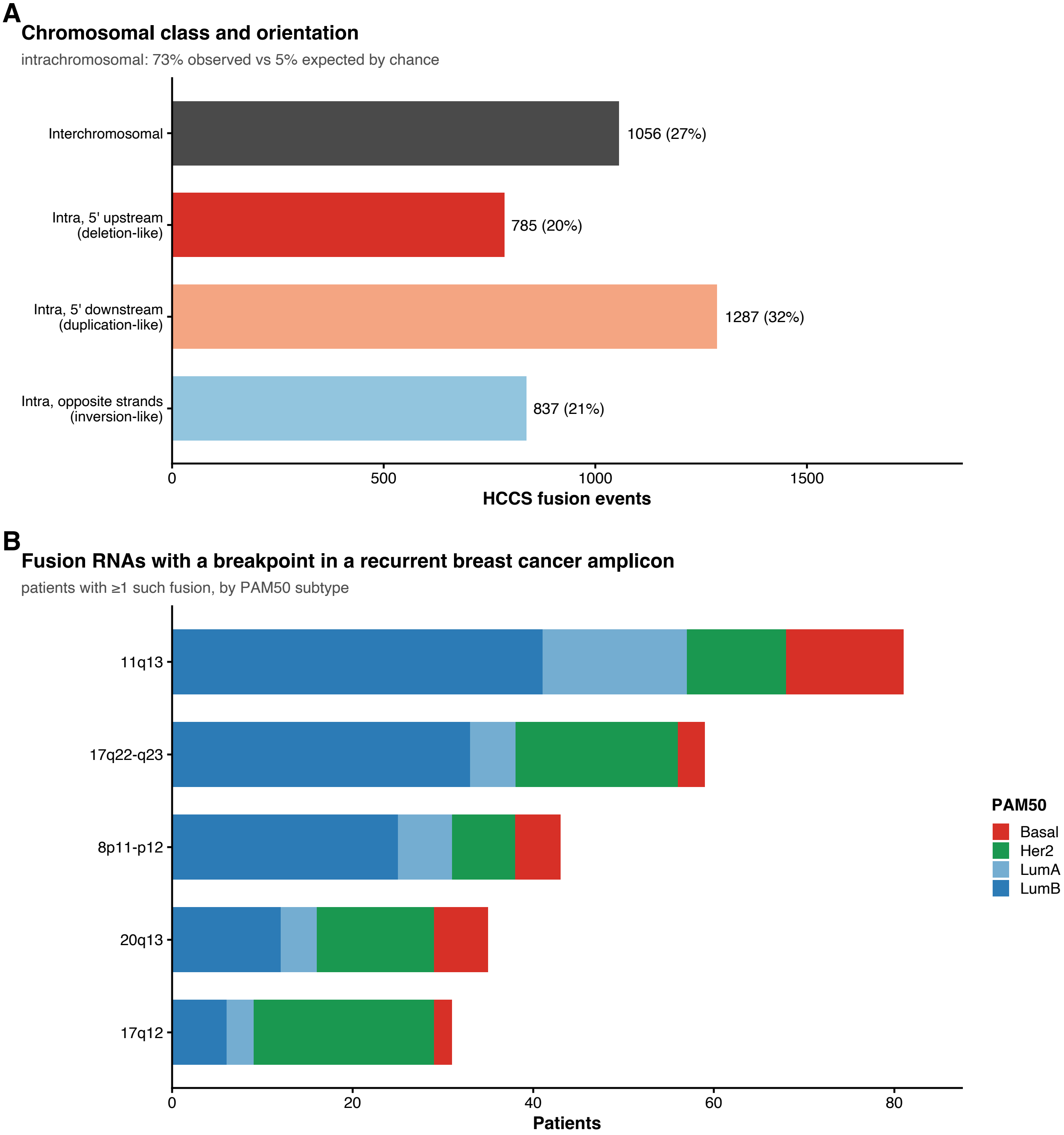



(A) Chromosomal class and orientation of the 3,965 patient-level events: interchromosomal; intrachromosomal with the 5′ partner upstream on the same strand (deletion- or read-through-like), downstream (duplication-like), or on opposite strands (inversion-like). (B) Patients with ≥ 1 HCCS fusion with a breakpoint in one of five recurrent breast cancer amplicons (8p11–p12, 11q13, 17q12, 17q22–q23, 20q13), by PAM50 subtype. Supplementary Table S3E, S3F.

### Supplementary Figure S4. Tumor suppressor gene rearrangements in tumor RNA and plasma.

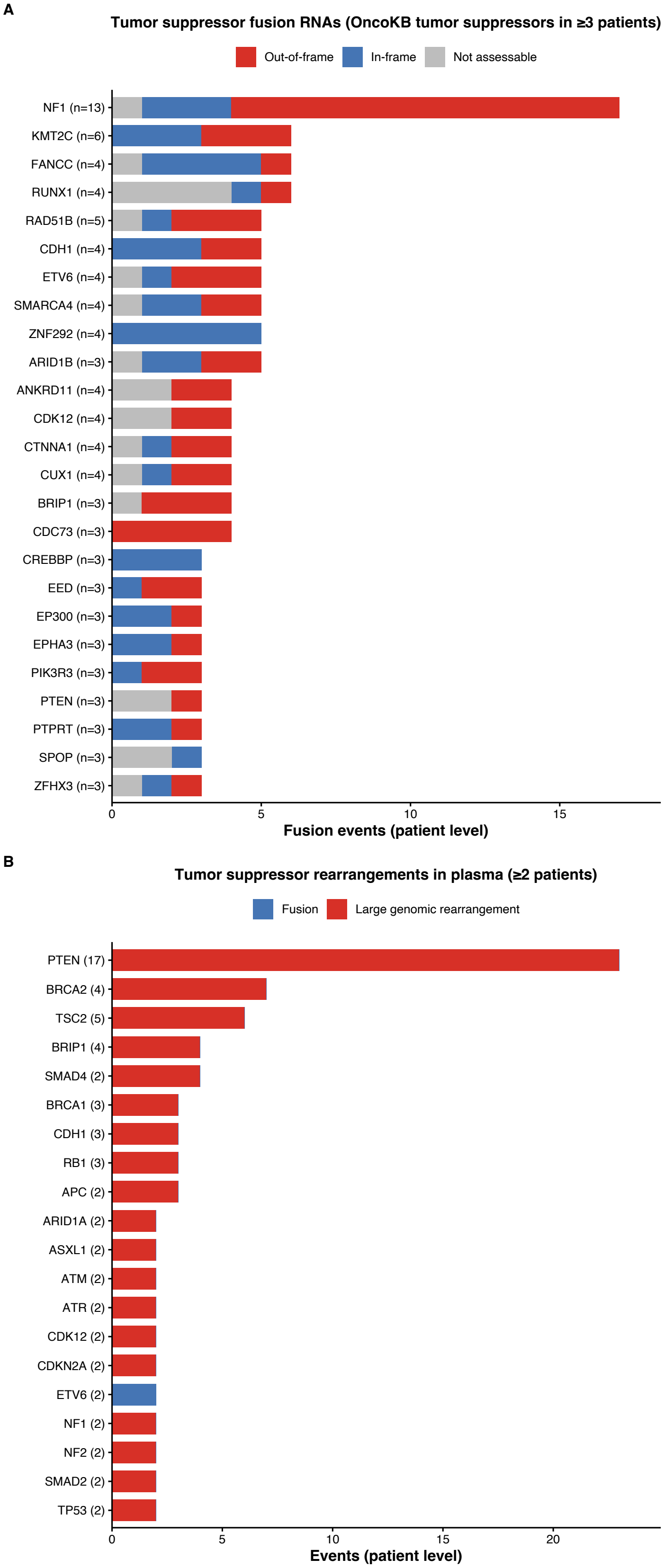


(A) Patient-level HCCS fusion events in OncoKB tumor suppressor genes with ≥ 3 patients (labels, patients; a patient can have several events), by predicted coding consequence; across all 112 tumor suppressor partners, 50% of assessable events were out-of-frame. (B) Events in OncoKB tumor suppressor genes detected in ≥ 2 patients of the plasma research cohort (labels, patients), split into fusions and large genomic rearrangements (LGR). Supplementary Tables S2E and S5B.

### Supplementary Figure S5. Pathognomonic fusions are outlier-expressed, and their partner genes are CRISPR dependencies in fusion-positive cell lines.

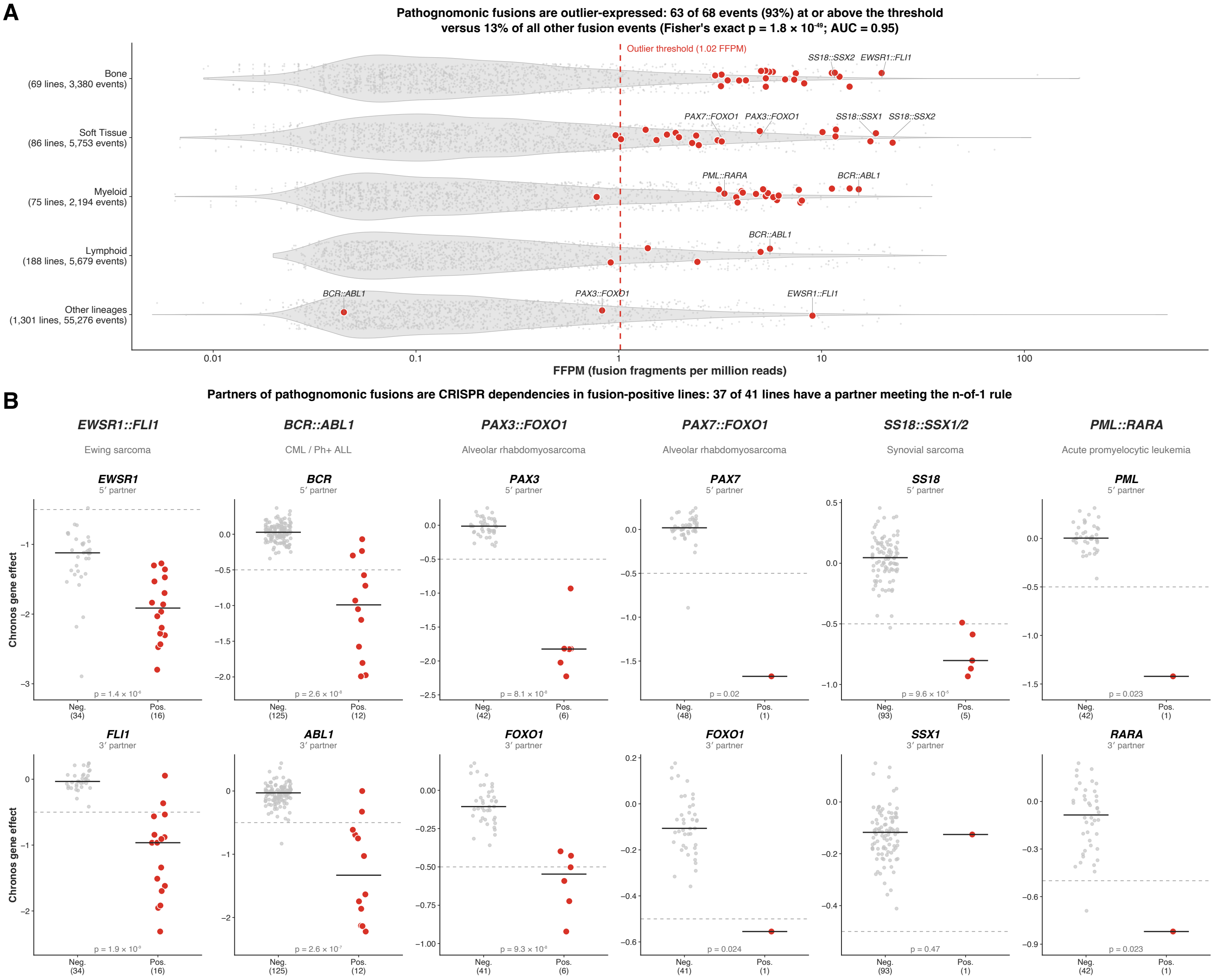



(A) FFPM of the 68 pathognomonic fusion events (red; EWSR1::FLI1, BCR::ABL1, PML::RARA, PAX3::FOXO1, PAX7::FOXO1, SS18::SSX1 and SS18::SSX2) and of all other two-gene fusion events (gray) in every cell line with fusion calls, by lineage (one event per fusion and line; log scale). Dashed line, the outlier threshold (Q3 + 1.5 × IQR, 1.02 FFPM). (B) Chronos gene effect of the 5′ and 3′ partners in lines carrying the fusion at or above the threshold (red) versus fusion-negative lines of the disease lineages (gray); bars, medians; dashed line, Chronos −0.5; one-sided Wilcoxon rank-sum test. EWSR1 is a dependency in 99% of lines and was not counted; SSX2 is not in the CRISPR library. Supplementary Table S4A.

### Supplementary Figure S6. Robustness of fusion dependency predictors.

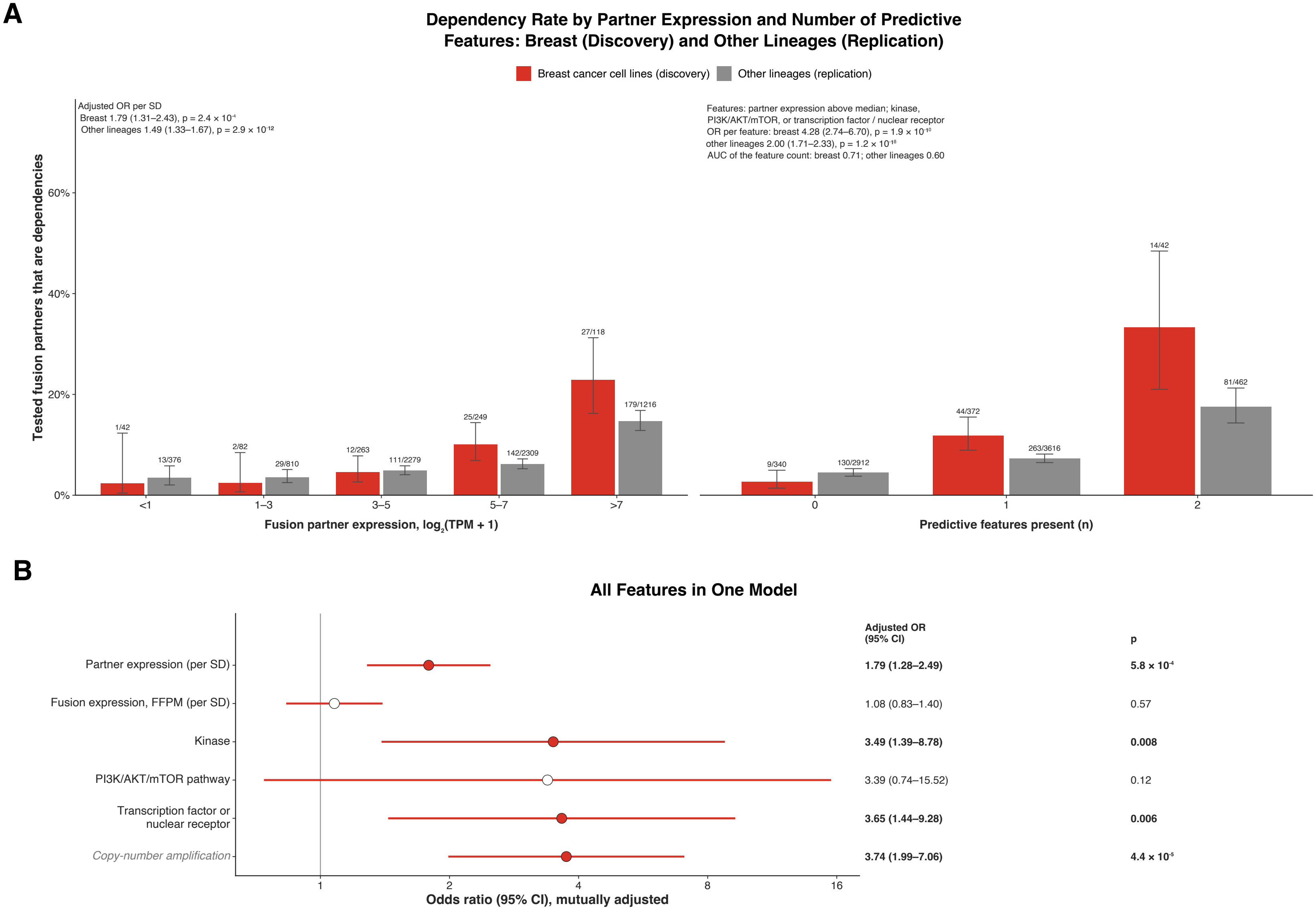


(A) Proportion of tested fusion partners that are dependencies (dependencies/tested; error bars, 95% Wilson CIs) by partner mRNA expression (left) and by the number of predictive features present (right), in breast cancer cell lines (red; discovery) and in cell lines of 28 other lineages (gray; replication). Predictive features: partner expression above the median of tested partners, and membership in a gene class (kinase, PI3K/AKT/mTOR, or transcription factor or nuclear receptor; as in Fig. 5C). (B) Odds ratios with all features in a single model (breast; filled points, $p < 0.05$; gray italics, the copy-number covariate), including fusion transcript abundance, which is not shown in Fig. 5C. Supplementary Table S4F.

### Supplementary Figure S7. Robustness of the matched-background enrichment of dependencies among fusion partners.

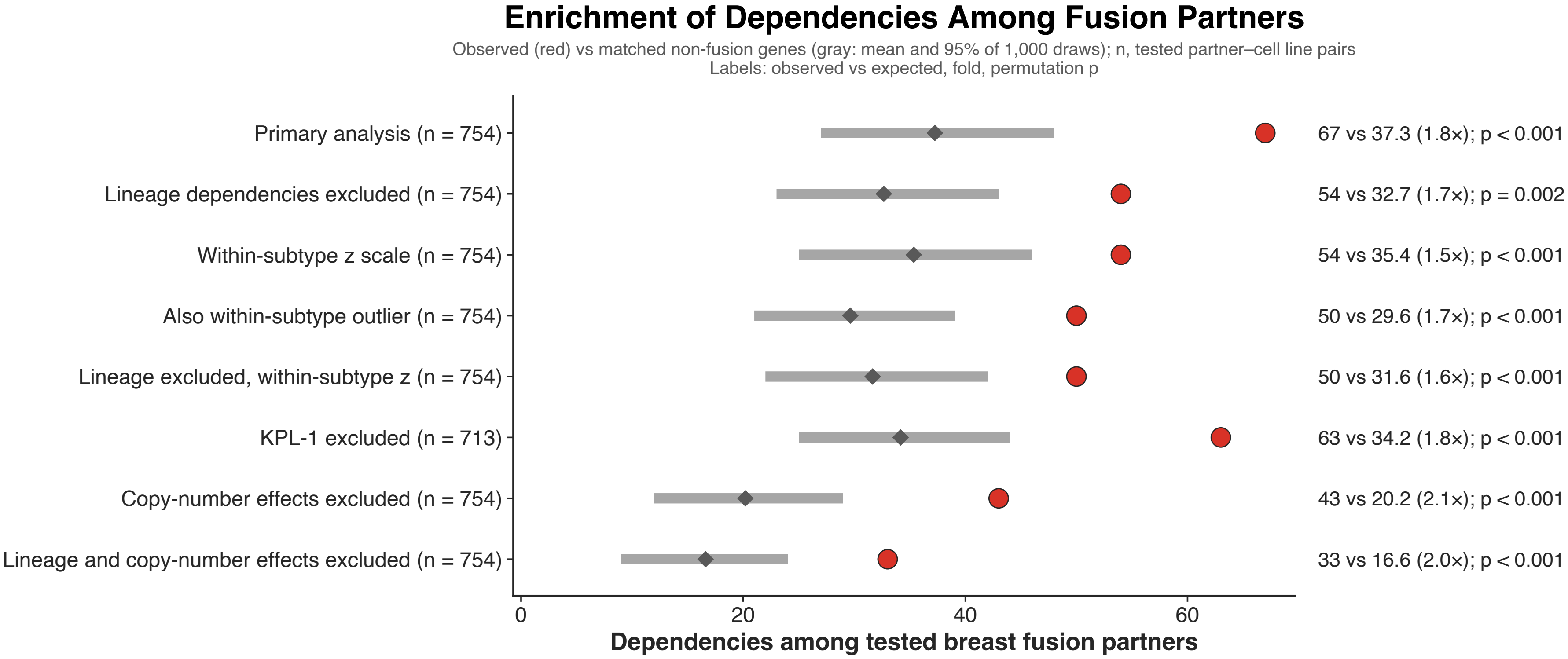



Dependencies observed among the tested breast fusion partner–cell line pairs (red) and expected among expression- and copy-number-matched non-fusion genes of the same line (gray; diamond, mean; bar, 95% of 1,000 draws), under the primary definition and under variants applied identically to observed and matched genes. Lineage dependencies, dependencies (Chronos $< -0.5$) in more than half of the other breast lines of the receptor subtype; KPL-1 is an MCF-7 derivative; copy-number effects, amplified and not deeper than 95% of matched genes. Labels, observed versus expected (fold) and permutation p. Supplementary Table S4E.

### Supplementary Figure S8. Copy number and breast fusion dependencies.

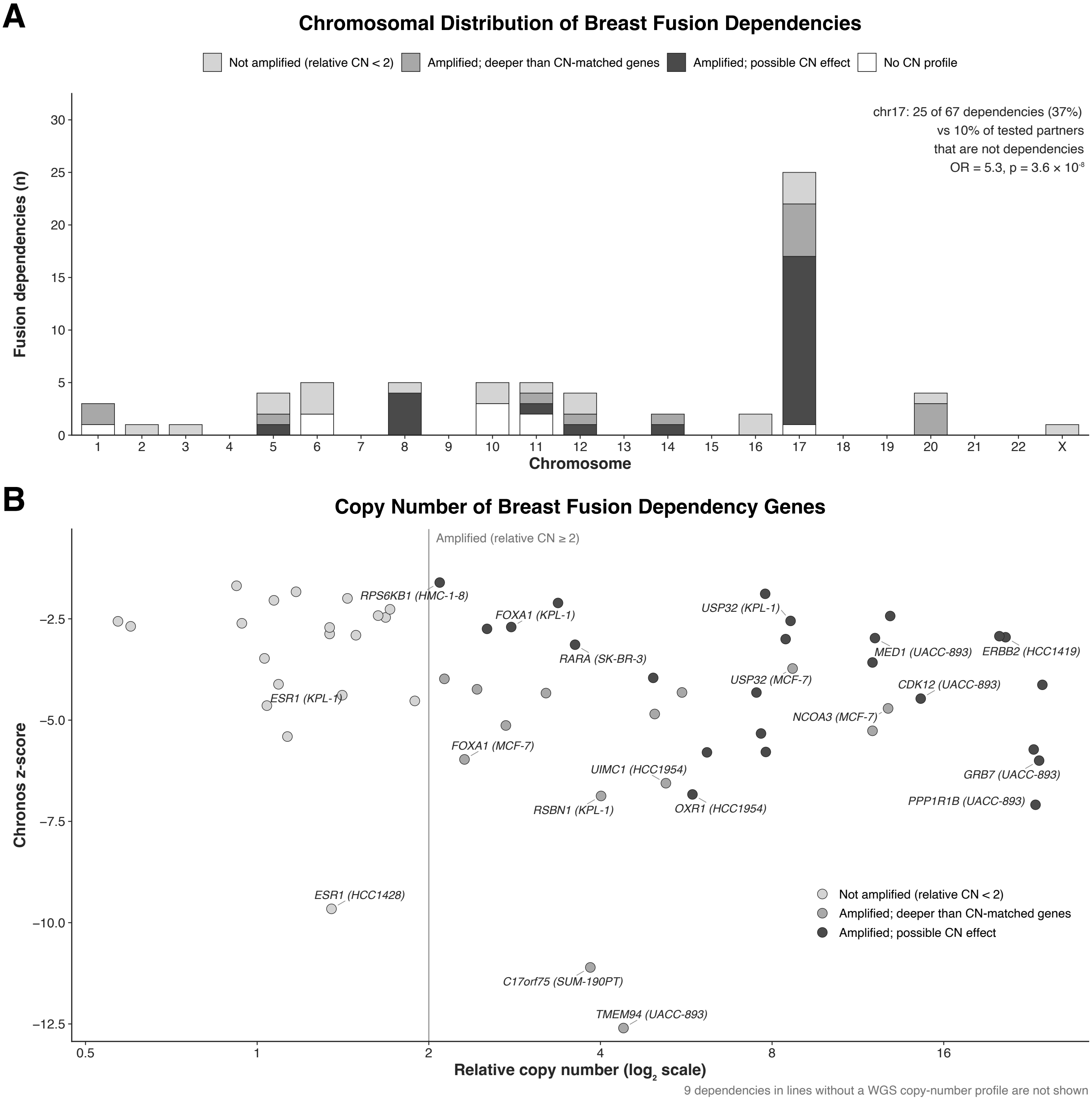



(A) Chromosomal distribution of the 67 breast fusion dependencies by copy-number (CN) class. (B) Relative CN of each dependency gene in its fusion-positive line versus Chronos z-score. Amplified dependencies (relative CN ≥ 2) were ranked against non-fusion genes of the same line matched for expression and CN (as in Fig. 5D): mid-gray, deeper than ≥ 95% of matched genes (n = 14); dark gray, possible CN effect (n = 24); light gray, not amplified (n = 20); white (A), no CN profile (n = 9; not shown in B). Supplementary Table S4C.

### Supplementary Figure S9. Attribution of fusion partner dependencies: categories, guide placement, RNA interference and copy number at the guide cut sites.

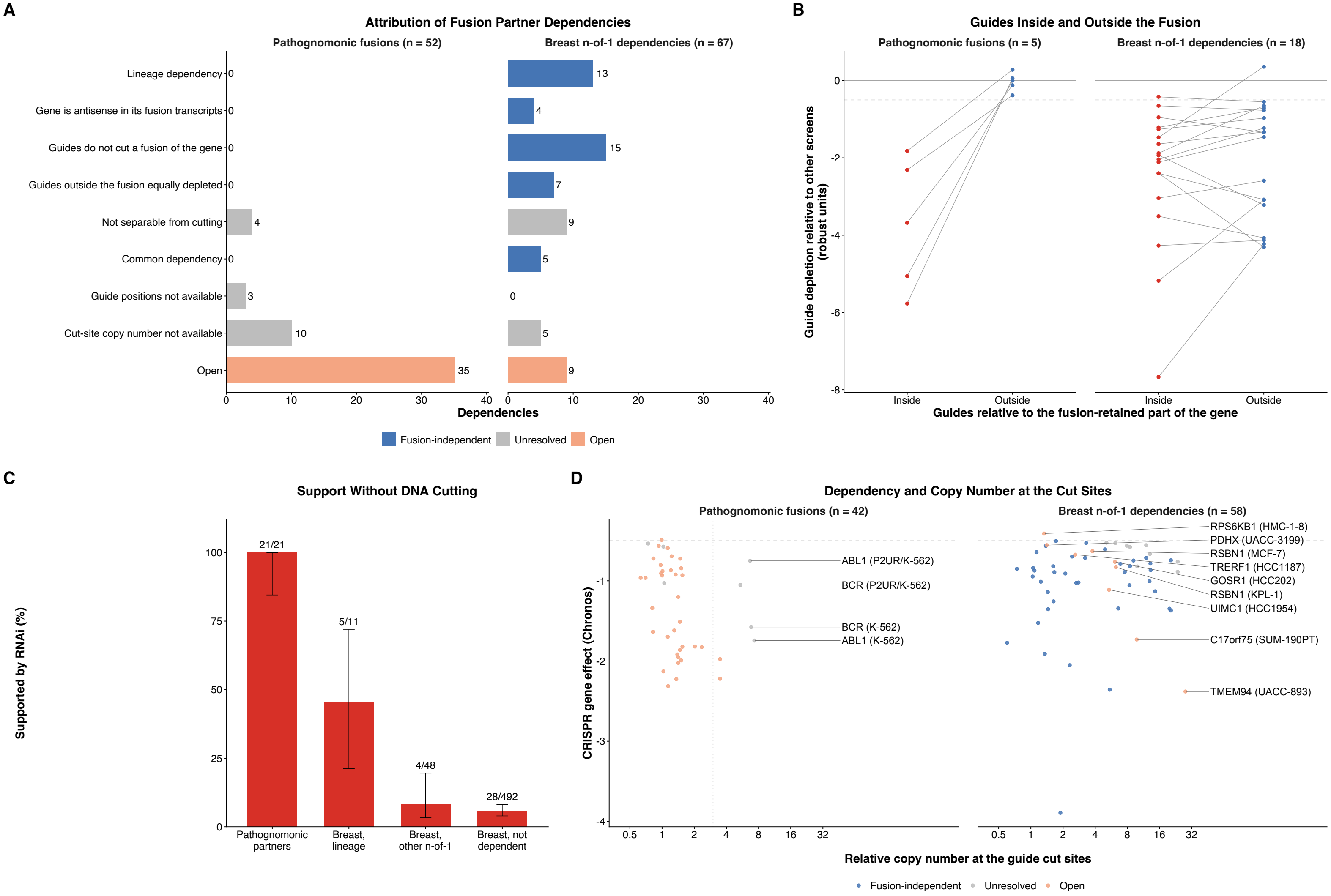



(A) Breast n-of-1 fusion partner dependencies (n = 67) and dependencies on partners of pathognomonic fusions (n = 52) by the first attribution category that applied (Supplementary Methods): blue, fusion-independent; gray, unresolved; light red, open. (B) Depletion of guides that cut inside (red) versus outside (blue) the fusion-retained part of the gene, for dependencies with guides on both sides; each line is one dependency; dashed line, the depletion threshold. (C) Dependencies supported by RNA interference (DEMETER2 $z < -1.5$); n/N above bars; error bars, 95% Wilson CI. (D) Chronos gene effect against relative copy number at the guide cut sites (dashed line, dependency threshold; dotted line, relative copy number 3); labels, open breast dependencies and pathognomonic partner dependencies not separable from cutting. Supplementary Table S4H–K.

### Supplementary Figure S10. Detection and clonal representation of rearrangements in plasma.

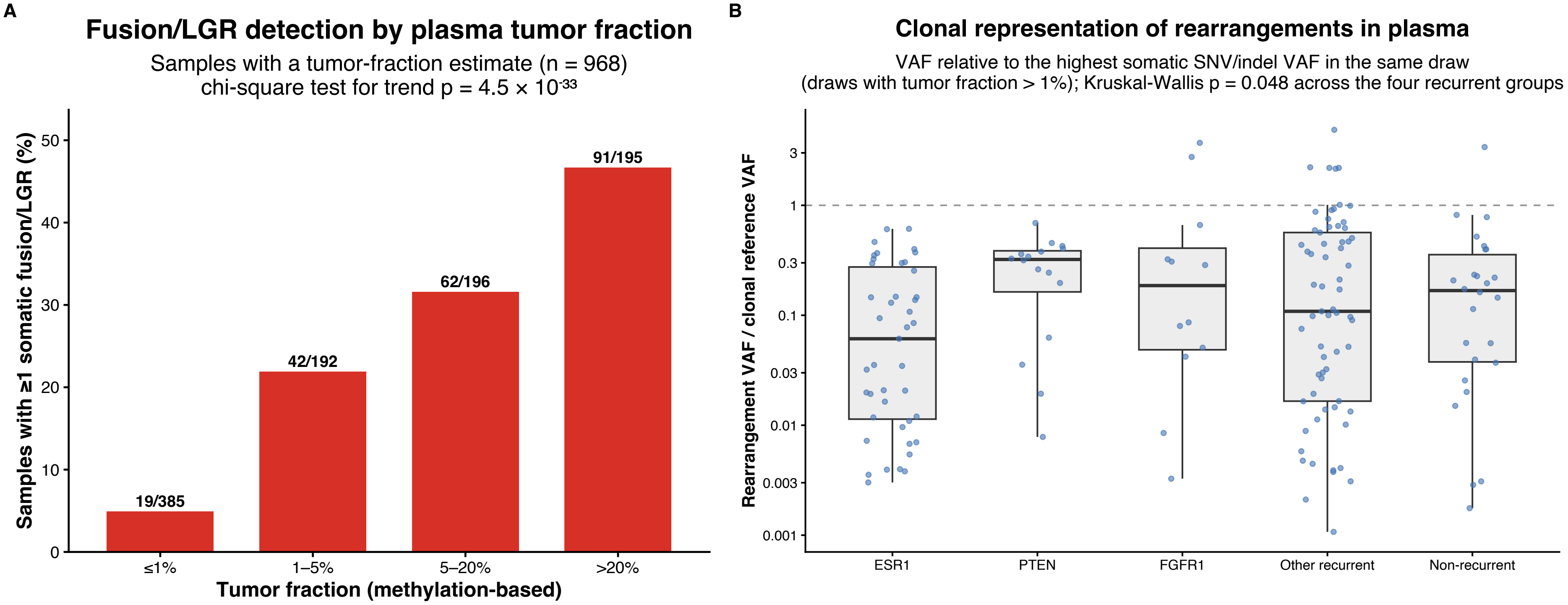



(A) Proportion of successful plasma samples with ≥ 1 somatic fusion or large genomic rearrangement by methylation-based tumor fraction (labels, detected/total; chi-square test for trend). (B) Rearrangement VAF divided by the highest somatic SNV/indel VAF in the same draw, for the draw with the highest rearrangement VAF per patient and gene group, in draws with tumor fraction > 1% (log scale; boxes, median and interquartile range; dashed line, ratio 1; Kruskal–Wallis test across the four recurrent groups). Supplementary Table S5C, S5E.

### Supplementary Figure S11. Co-alterations in ESR1 fusion-positive patients of the plasma research cohort.

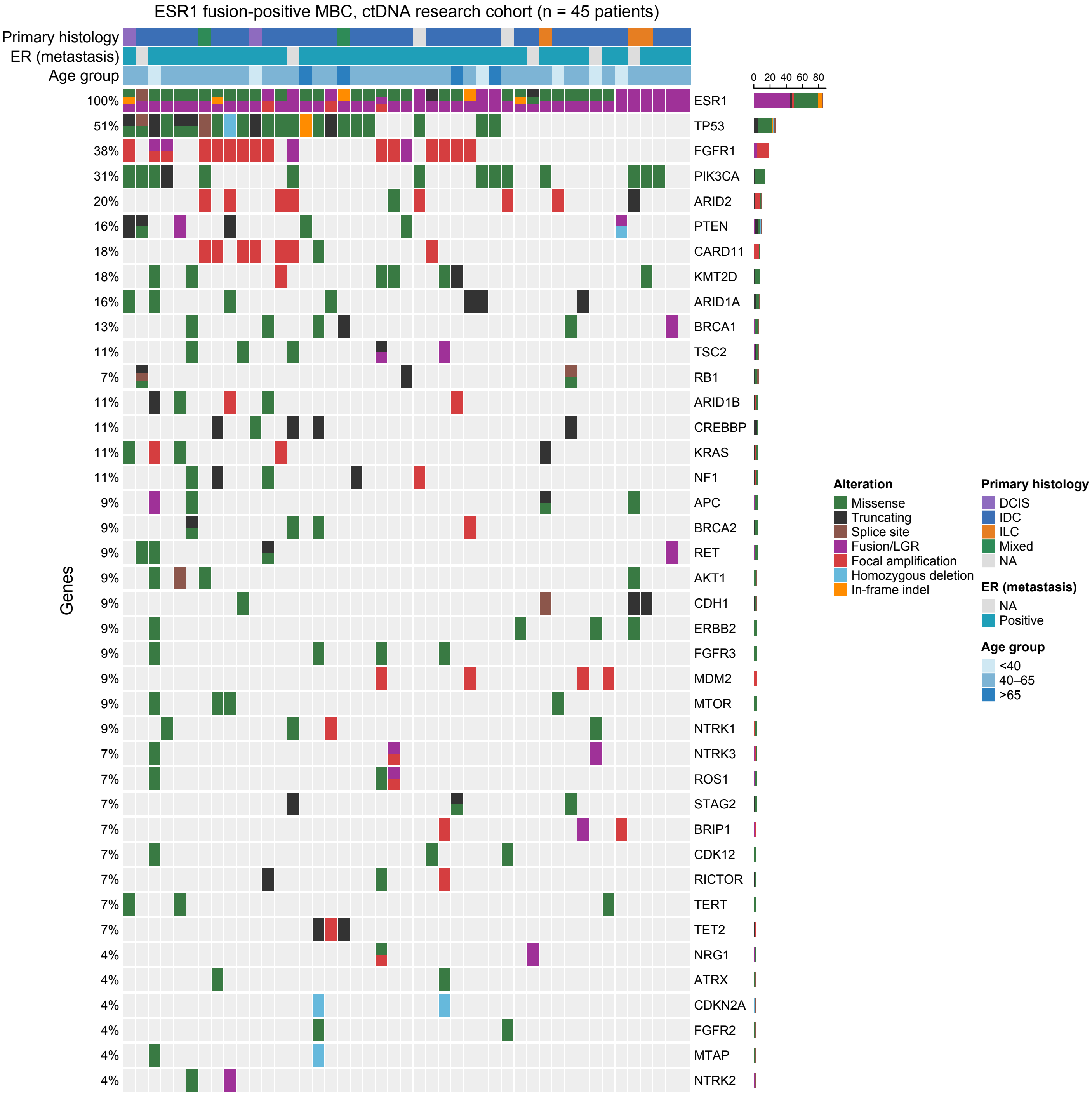



Somatic alterations detected by ctDNA in the 45 ESR1 fusion-positive patients of the plasma research cohort (one column per patient, last fusion-positive draw; the 40 most frequently altered genes of the OncoKB level 1–4 breast or solid-tumor list plus selected breast cancer genes). Copy-number alterations are limited to focal amplifications and homozygous deletions. Left, percentage of patients with an alteration of the gene; right, number of alterations by type. Top tracks: primary histology (DCIS, ductal carcinoma in situ; IDC, invasive ductal carcinoma; ILC, invasive lobular carcinoma), ER status of the metastasis and age group.

### Supplementary Figure S12. Transcriptional programs of ESR1 fusion-positive luminal B tumors.

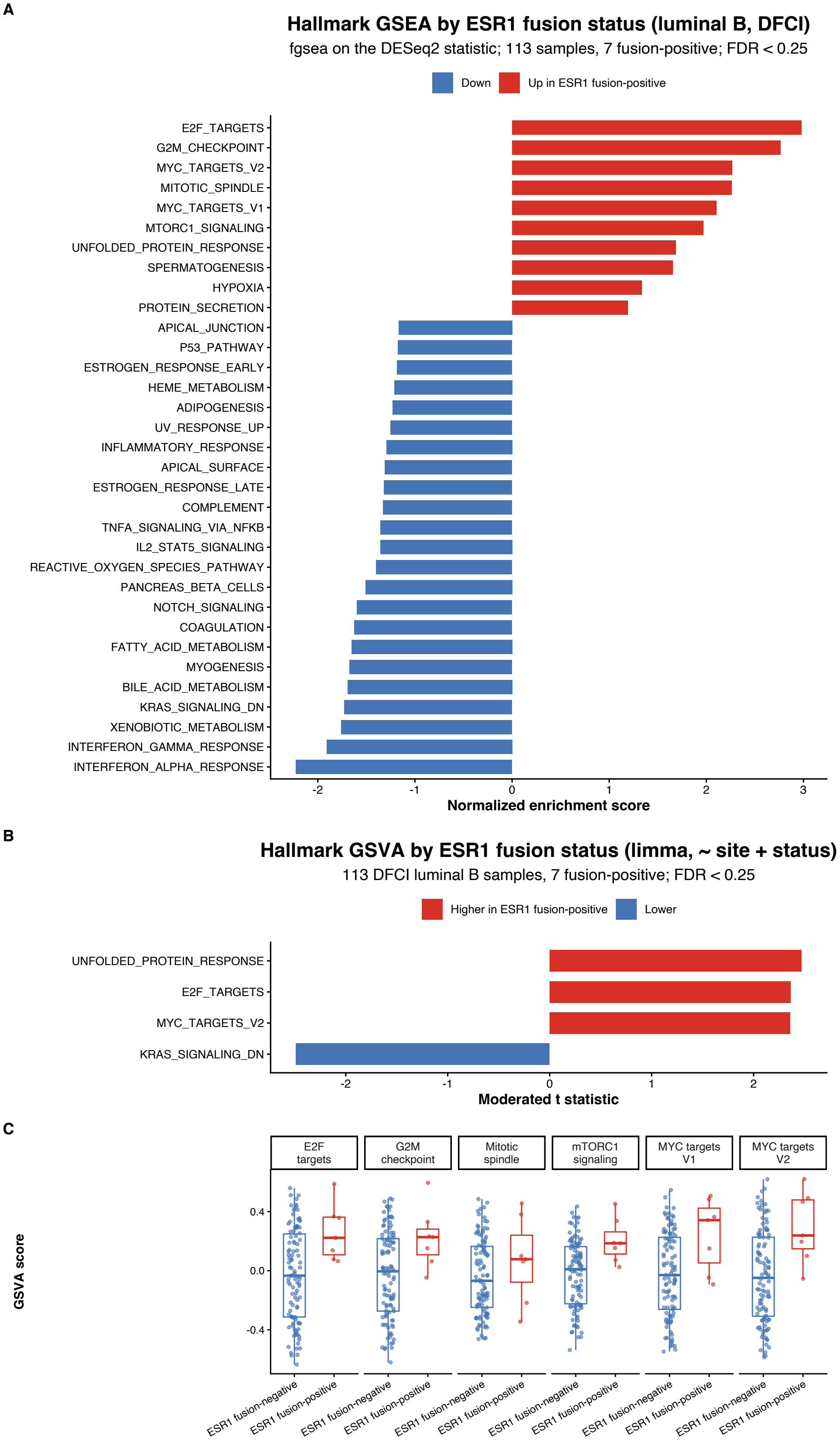



(A) Hallmark gene sets enriched in ESR1 fusion-positive versus -negative DFCI luminal B tumors with an annotated metastatic site (DESeq2 ~ metastatic site + fusion status; fgsea on the Wald statistic; FDR < 0.25). (B) Hallmark GSVA scores compared with limma (~ metastatic site + fusion status): moderated t statistics for sets with FDR < 0.25. (C) GSVA scores of six proliferation-associated Hallmark programs by fusion status (descriptive). Supplementary Table S6E–G.

### Supplementary Figure S13. Recurrent fusion RNA partners without the OncoKB selection.

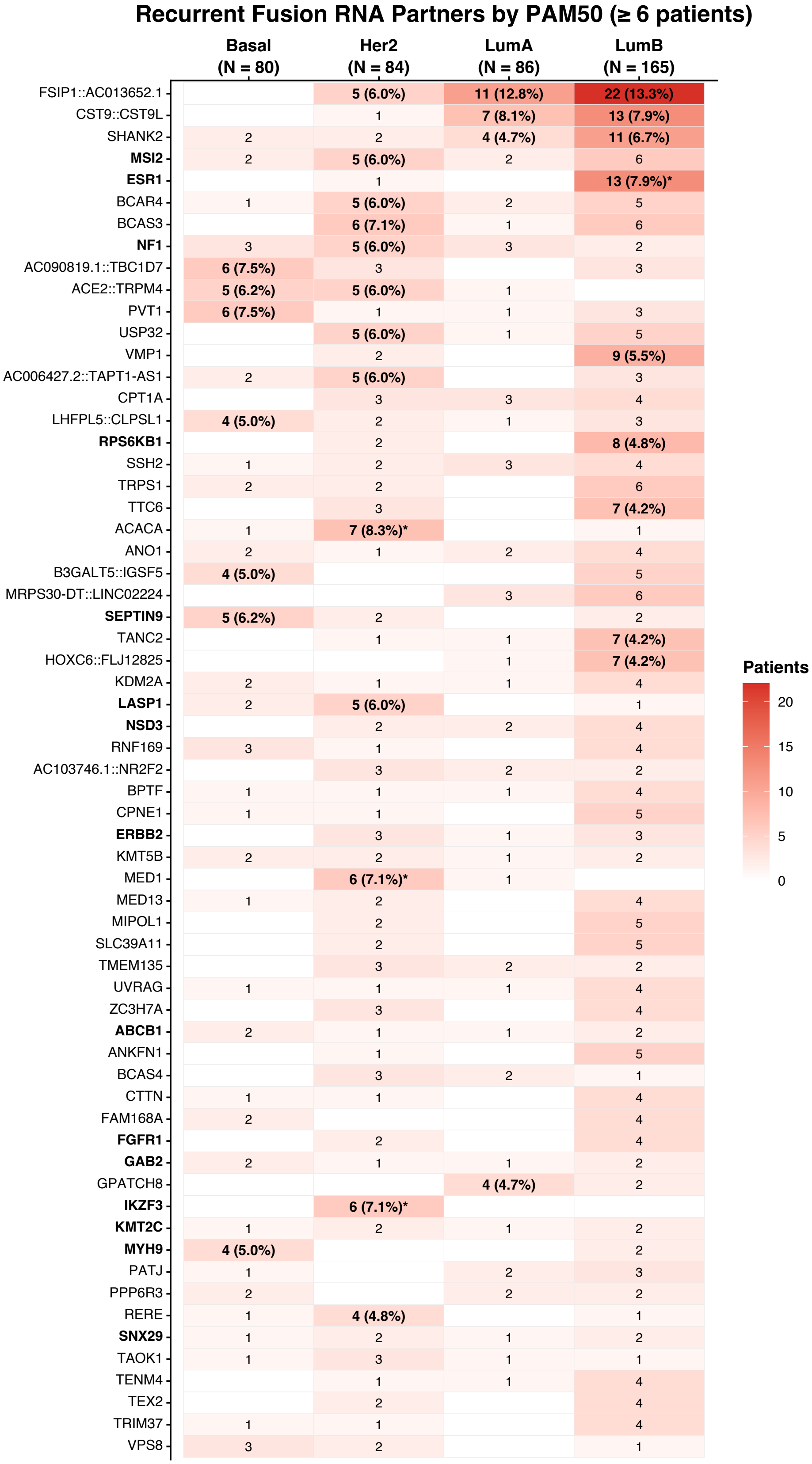

**Recurrent Fusion RNA Partners by PAM50 (≥ 6 patients)**

| | Basal (N = 80) | Her2 (N = 84) | LumA (N = 86) | LumB (N = 165) |
| --- | --- | --- | --- | --- |
| FSIP1::AC013652.1 | | **5 (6.0%)** | **11 (12.8%)** | **22 (13.3%)** |
| CST9::CST9L | | 1 | **7 (8.1%)** | **13 (7.9%)** |
| SHANK2 | 2 | 2 | **4 (4.7%)** | **11 (6.7%)** |
| **MSI2** | 2 | **5 (6.0%)** | 2 | 6 |
| **ESR1** | | 1 | | **13 (7.9%)*** |
| BCAR4 | 1 | **5 (6.0%)** | 2 | 5 |
| BCAS3 | | **6 (7.1%)** | 1 | 6 |
| **NF1** | 3 | **5 (6.0%)** | 3 | 2 |
| AC090819.1::TBC1D7 | **6 (7.5%)** | 3 | | 3 |
| ACE2::TRPM4 | **5 (6.2%)** | **5 (6.0%)** | 1 | |
| PVT1 | **6 (7.5%)** | 1 | 1 | 3 |
| USP32 | | **5 (6.0%)** | 1 | 5 |
| VMP1 | | 2 | | **9 (5.5%)** |
| AC006427.2::TAPT1-AS1 | 2 | **5 (6.0%)** | | 3 |
| CPT1A | | 3 | 3 | 4 |
| LHFPL5::CLPSL1 | **4 (5.0%)** | 2 | 1 | 3 |
| **RPS6KB1** | | 2 | | **8 (4.8%)** |
| SSH2 | 1 | 2 | 3 | 4 |
| TRPS1 | 2 | 2 | | 6 |
| TTC6 | | 3 | | **7 (4.2%)** |
| ACACA | 1 | **7 (8.3%)*** | | 1 |
| ANO1 | 2 | 1 | 2 | 4 |
| B3GALT5::IGSF5 | **4 (5.0%)** | | | 5 |
| MRPS30-DT::LINC02224 | | | 3 | 6 |
| **SEPTIN9** | **5 (6.2%)** | 2 | | 2 |
| TANC2 | | 1 | 1 | **7 (4.2%)** |
| HOXC6::FLJ12825 | | | 1 | **7 (4.2%)** |
| KDM2A | 2 | 1 | 1 | 4 |
| **LASP1** | 2 | **5 (6.0%)** | | 1 |
| **NSD3** | | 2 | 2 | 4 |
| RNF169 | 3 | 1 | | 4 |
| AC103746.1::NR2F2 | | 3 | 2 | 2 |
| BPTF | 1 | 1 | 1 | 4 |
| CPNE1 | 1 | 1 | | 5 |
| **ERBB2** | | 3 | 1 | 3 |
| KMT5B | 2 | 2 | 1 | 2 |
| MED1 | | **6 (7.1%)*** | 1 | |
| MED13 | 1 | 2 | | 4 |
| MIPOL1 | | 2 | | 5 |
| SLC39A11 | | 2 | | 5 |
| TMEM135 | | 3 | 2 | 2 |
| UVRAG | 1 | 1 | 1 | 4 |
| ZC3H7A | | 3 | | 4 |
| **ABCB1** | 2 | 1 | 1 | 2 |
| ANKFN1 | | 1 | | 5 |
| BCAS4 | | 3 | 2 | 1 |
| CTTN | 1 | 1 | | 4 |
| FAM168A | 2 | | | 4 |
| **FGFR1** | | 2 | | 4 |
| **GAB2** | 2 | 1 | 1 | 2 |
| GPATCH8 | | | **4 (4.7%)** | 2 |
| **IKZF3** | | **6 (7.1%)*** | | |
| **KMT2C** | 1 | 2 | 1 | 2 |
| **MYH9** | **4 (5.0%)** | | | 2 |
| PATJ | 1 | | 2 | 3 |
| PPP6R3 | 2 | | 2 | 2 |
| RERE | 1 | **4 (4.8%)** | | 1 |
| **SNX29** | 1 | 2 | 1 | 2 |
| TAOK1 | 1 | 3 | 1 | 1 |
| TENM4 | | 1 | 1 | 4 |
| TEX2 | | 2 | | 4 |
| TRIM37 | 1 | 1 | | 4 |
| VPS8 | 3 | 2 | | 1 |



Fusion RNA partner genes involved in at least 6 patients of the tumor RNA-seq cohorts, by PAM50 subtype (N per subtype under the labels). Numbers are patients; bold, at least 4% of the patients of the subtype. A::B, two genes fused with each other in at least 80% of the patients of each. Bold names, OncoKB cancer genes. *, enriched in the subtype (one-sided Fisher's exact test against the other subtypes; Benjamini–Hochberg $q < 0.25$). Supplementary Table S2H.
